# Tracking stimulus-driven foetal responses across sensory modalities with 2D ultrasound: a longitudinal study along the third trimester

**DOI:** 10.64898/2026.12.18.775154

**Authors:** Karol Poles, Samantha Roberta Ferrari, Alice Rossi Sebastiano, Roberta Nastruzzo, Manuela Oberto, Francesca Garbarini

**Author notes:** Correspondence: **Francesca Garbarini**, Manibus Lab, Psychology Department, University of Turin Via Verdi 10, 10124 Turin, Italy.

## Abstract

The development of foetal sensory responsiveness remains poorly understood, particularly regarding the temporal dynamics and spatial orientation of motor responses to non-visual stimulation. Using a longitudinal, multimodal and multi-measure approach across two studies on third-trimester foetuses, we investigated their responsiveness to lateralized acoustic and vibrotactile stimulations. Using 2D ultrasound, we compared eye-lens and head movement frequency before, during, and after stimulation, examining both the temporal dynamics and directional accuracy of responses relative to the stimulated side. Foetal heart rate (FHR) was also measured as complementary physiological index. Both acoustic and vibrotactile stimulation elicited time-locked increases in eye and head movements, supporting their sensitivity as behavioural markers of prenatal sensory responsiveness. However, distinct modality-related developmental patterns emerged. Vibrations elicited higher movement frequency, which increased markedly with gestational age, whereas responses to acoustic stimulation remained relatively stable. Notably, eye movements during acoustic stimulation were accurately oriented towards the sound source, a pattern not observed for head movements or vibrotactile stimulation. Eye movements were also more frequent than head movements across modalities. Finally, both types of stimulation were associated with a FHR pre-to-post increase. These findings indicate that prenatal sensory responsiveness follows modality-specific developmental trajectories, with increased motor reactivity to vibratory stimulation and spatially oriented ocular responses to sounds. Hence, this study provides the first evidence that both eye and head movements are sensitive markers of foetal reactivity to non-visual stimuli. Eye movements, in particular, provide a useful approach to investigate the development of sensory orienting before birth, potentially bridging prenatal and postnatal research on perceptual and attentional development.

## 1. Introduction

The developing foetal nervous system progressively acquires the ability to detect and respond to sensory information, yet how these emerging sensory capacities are reflected in foetal motor behaviour or how it evolves across gestation remains poorly understood. The present study investigates foetal eye and head movements in response to non-visual (acoustic and vibrotactile) stimulation, using 2D ultrasound to track foetal motor behaviour before, during and after stimulation. By examining the amount and directionality of stimulus-driven motor responses as well as modality-specific patterns, and by following a subsample of foetuses longitudinally across the third trimester, we aim to characterize the development of foetal reactions to external sensory inputs.

During late gestation, the human foetus becomes progressively more responsive to its sensory environment as a consequence of profound neurodevelopmental changes. Between 24-26 post conceptional weeks (PCW; about 26-28 weeks of gestational age, GA), synaptogenesis in the cortical plate and the penetration of thalamocortical afferents into the sensory cortices provide the anatomical substrate for the emergence of sensory-expectant activity (Kostovic & Jovanov-Milosevic, 2006; Kostovic & Judas, 2010). These processes, together with the subsequent maturation of thalamocortical projections, progressively support the transmission of somatosensory, auditory, and visual information from the periphery to the developing cortex. Sensory systems become functional in a broadly sequential order, from touch to vestibular and auditory function and, finally, vision (Lecanuet & Schaal, 1996; Borsani et al., 2019). This development is tightly intertwined with foetal motor maturation: spontaneous movements generate tactile, proprioceptive, and vestibular consequences that shape subsequent behaviours (Milh et al., 2007; Inaction et al., 2016; Kanazawa et al., 2022; Craighero et al., 2024). The motor behaviour itself changes considerably over gestation. From slow, stereotyped movements at 5-6 weeks GA (Fagard et al., 2018) and early reflex responses elicited by touch (Hooker, 1952), the motor repertoire progressively expands to include general movements (about 8 weeks GA; Hadders-Algra, 2007) and, in mid-to-late gestation, more sophisticated behaviours, such as motor anticipation (Reissland et al., 2014) and goal-directed hand-to-face interactions (Zoia et al., 2007; Fagard et al., 2018). As the uterine environment becomes increasingly restricted, movements are progressively adapted to these spatial constraints and become preferentially directed toward the foetus’s own body (Fagard et al., 2018; Marx & Nagy, 2015; Craighero et al., 2024). Foetuses not only show more self-touching, but their preferred targets tend to be the more densely innervated body regions (Zoia et al., 2007; Fagard et al., 2018), which becomes increasingly sensitive and responsive to sensory input. Moreover, movements become progressively more coupled with autonomic activity over gestation (DiPietro et al., 2015; Buss et al., 2009; Kurjak et al., 2005), as reflected in the increasing covariation between motor activity and heart rate patterns. Notably, this prenatal motor-cardiac coupling has been shown to predict neonatal brainstem auditory evoked potentials (BAEP) parameters, linking prenatal neurobehavioral organisation to subsequent auditory pathway maturation (DiPietro et al., 2010). Foetal motor behaviour and physiology therefore may provide a window into how the developing nervous system processes external inputs also before birth.

Among the motor behaviours investigated as potential indicators of sensory processing, gross movements have been extensively studied using ultrasound. During the third trimester, foetuses show non-reflexive responses to internal sensations and external stimulations (Marx & Nagy, 2015, 2017; Fagard et al., 2018; Das et al., 2020): motor responses to vibroacoustic stimuli are present from about 26 weeks GA (Grant-Beuttler et al., 2011), arm, head, and mouth movements have been shown to vary in response to maternal touch and voice (Marx & Nagy, 2015). At the physiological level, foetal heart rate (FHR) accelerations to sound and vibroacoustic stimulation have also been documented during the same developmental stage (Johansson et al., 1992; Buss et al., 2009; Hibiya et al., 2020), with effects on FHR that can persist beyond the stimulation period (Gagnon et al, 1986). Another physiological measure used to investigate prenatal responses to external stimulation is foetal magnetoencephalography (fMEG), a non-invasive neuroimaging technique that provides access to foetal cortical activity (Preissl et al., 2004; Lowery et al., 2009; Dunn et al., 2015). fMEG studies have documented auditory-evoked responses to tone bursts from as early as 27-29 weeks GA, as well as responses to changes in sound frequency (Schleussner et al., 2001; Holst et al., 2005; Draganova et al., 2005) and visual-evoked responses to flashes from 28 weeks GA (Eswaran et al., 2004; 2005), with cortical response decrement observed after stimulus repetition (Matuz et al., 2012). However, the technical demands of fMEG and its sensitivity to artefacts have limited sample sizes and methodological consistency. Ultrasound-based behavioural and cardiac markers therefore offer a more accessible approach to investigate foetal sensory responsiveness. The existing literature, however, have relied largely on FHR or on gross-movement categories often coded over coarse time windows, and evidence on foetal motor responses comes predominantly from cross-sectional designs or small longitudinal samples (Grant-Beuttler et al, 2011).

Against this background, eye and head movements represent promising markers of foetal responsiveness, as they may provide a more fine-grained behavioural measure while retaining the accessibility of standard ultrasound-based assessments. They are part of the spontaneous motor repertoire of the foetus from the second trimester (Birnholz, 1981), are included in antenatal neurobehavioral assessment (Kurjak et al., 2005) and, importantly, their direction and temporal dynamics can be tracked using standard 2D ultrasound, potentially allowing a more detailed characterization of stimulus-driven responses than conventional gross-movement coding affords. For instance, recent studies using 4D and 2D ultrasound have shown that foetuses from approximately 31-34 weeks GA turn their heads toward face-like visual stimuli (Reid et al., 2017; Reissland et al., 2020) and move their eyes in response to light (Donovan et al., 2020). In a previous study, we also validated the tracking of eye-lens movements in response to salient face-like stimuli (Ronga et al., 2025), demonstrating ocular responses at 26 weeks GA. In all these recent studies, however, the stimuli were visual, and the eye is the sensory organ of vision, which makes ocular orienting a natural response. Whether eye and head movements also index the processing of non-visual inputs and whether they have a directional orientation, remains largely unexplored. To our knowledge, eye and head movements have not been systematically compared across different non-visual modalities using a longitudinal approach. This question is also relevant to establish continuity between prenatal and postnatal research. In newborns and infants, eye movements and preferential looking are long-established measures of cognitive and perceptual competencies (Aslin, 2007), including sensory discrimination (Wertheimer, 1961; Fantz, 1963; Craighero et al., 2011; Orioli et al., 2018) and multisensory integration (Zmyj et al., 2011; Filippetti et al., 2013; 2015; Della Longa et al., 2020). Head movements have also been used to investigate newborns and infants’ ability to orient toward lateralised sounds (Muir and Field, 1979; Weiss et al., 1988; Muir et al., 1989; Morrongiello et al., 1994).

Finally, acoustic and vibrotactile stimulation provide an informative contrast for investigating foetal responses to non-visual sensory inputs. In utero, the external sound reaches the cochlea through bone and fluid conduction, as the outer and middle ears are fluid-filled (Gerhardt & Abram, 2000; Sohmer et al., 2001), while low-frequencies sounds are attenuated only modestly by maternal tissues (Bienkowska & Mitas, 2018). Acoustic and vibratory energy may therefore follow partly shared transmission routes (Gagnon et al., 1986), whereas vibration additionally engages cutaneous receptors (Lecanuet & Schaal, 1996). Vibroacoustic stimulation, the most commonly used stimulus in prenatal research, delivers both acoustic and tactile components together, making it difficult to disentangle between these two sensory components (Craighero et al., 2024).

Here, using 2D ultrasound, we tracked foetal motor dynamics before, during and after brief, lateralized acoustic or vibrotactile stimuli delivered with separate devices and at different frequencies selected to limit the overlap between theses sensorial components. Our main aim was to systematically test whether foetal eye-lens and head movements show stimulus-locked responses to non-visual stimulation. We further asked whether the direction of these movements and the type of responding marker (eye and head) differ between acoustic and vibrotactile modality, and whether responses change across late gestation. To this end, we conducted two experiments with identical procedures, one per modality, in two samples of foetuses (acoustic, N = 36; vibrotactile, N = 32) along the third trimester of gestation. Both experiments included a longitudinal subsample (N = 18 per experiment) tested at 26, 32 and 37 weeks GA, which allowed us to track changes in responses across ages. As a complementary physiological index, we examined whether FHR, measured with pulsed-wave Doppler before and after the stimulation tasks and sham condition, was modulated by stimulation.

Together, these measures aim to characterize stimulus-driven responses to non-visual sensory inputs during the prenatal development, while establishing behavioural and physiological markers that may help bridge prenatal and postnatal research on the early development of sensory processing.

## 2. Materials and methods

### 2.1. Participants

For the present study, forty-three healthy women with physiological pregnancies and normal foetal-maternal outcomes were recruited at Sant’Anna University Hospital, Città della Salute e della Scienza (Torino, Italy). All participants took part in at least one experimental session (acoustic and/or vibrotactile). Only women with a normal BMI (between 18.5 and 24.9) at the beginning of the pregnancy were included. A total of 1620 ultrasound single-recordings (850 for the acoustic experiment and 770 for the vibrotactile one) were collected at different foetal gestational ages (hereafter, GA) within the third trimester, starting as early as 26-27 weeks (Tp1), with follow-up recordings at 32-33 weeks (Tp2) and 36-37 weeks (Tp3). The GA of the foetuses included in the study was verified in each session by a gynaecologist through sonographic scan. All participants (the mothers of the observed foetuses) gave their written informed consent to participate in the study, which conformed to the standards required by the Declaration of Helsinki and was approved by the Ethical Committee of Sant’Anna University Hospital, Città della Salute e della Scienza, Torino, Italy (prot. n. 0121061; 14/12/2017-17/01/2023).

#### 2.1.1. Acoustic Experiment

Thirty-eight healthy pregnant volunteers participated in the acoustic experiment. Two participants who only performed one session (Tp1) were excluded during data acquisition: one due to technical problems with the ultrasound system and one due to a pathological finding at the subsequent routine clinical examination. Furthermore, four recordings were excluded: two due to poor image quality (noisy image), and two due to unfavourable foetal position (did not allow adequate visualization of the eyes or head). Of the remaining 36 pregnant participants (mean age = 32.09 ± 0.42 years; mean BMI = 22.37 ± 0.33) 8 completed only one timepoint; 10 completed two timepoints, and 18 completed all three timepoints (*longitudinal sample*). A total of 82 ultrasound recording sessions were then entered in the full sample’s analyses: thirty-one acquisitions collected at Tp1, twenty-eight acquisitions collected at Tp2 and twenty-three acquisitions collected at Tp3 (see *Supplementary Materials, Table S1,* for a detailed description of the full sample).

The longitudinal sample consisted of the eighteen participants (mean age 32 ± 0.95; BMI 21.89 ± 0.69; foetal gender: 8 males, 10 females) who performed all the recording sessions (i.e., Tp1, Tp2 and Tp3) with no dropouts, for a total of 540 single acquisitions (Table 1).

**Table 1.** Gestational age (GA) and foetal position across timepoints in the longitudinal Acoustic Task sample. Means GA are reported as mean days ± SEM and as weeks + days. Foetal presentation (cephalic vs breech) and counts of specific foetal head positions are reported for each timepoint.

| **Timepoint** | **range GA** | **mean GA** | **Foetal<br>presentation** | **Foetal<br>position** |
|---|---|---|---|---|
| **Tp1** | 176-199 (d) | 186.89 ± 1.52 (d)<br>≈ **27+0 (w+d)** | Cephalic (11)<br>Breech (7) | OP (1); LOA (1); ROP (3); LOP (1); ROT (1); LOT (4);<br>RSA (1); LSA (1); LSP (1); RST (3); LST (1); |
| **Tp2** | 217-242 (d) | 227.67 ± 2.04 (d)<br>**≈ 32+6 (w+d)** | Cephalic (15)<br>Breech (3) | OA (1); OP (1); LOA (3); ROP (3); LOP (2); ROT (1); LOT (4);<br>RSP (2); LSP (1); |
| **Tp3** | 246-273 (d) | 256.78 ± 1.58 (d)<br>**≈ 36+6 (w+d)** | Cephalic (16)<br>Breech (2) | OA (2); OP (1); ROA (1); LOA (2); LOP (4); ROT (2); LOT (4);<br>LSA (1); RSP (1); |

Foetal position: OA = Occiput Anterior; OP = Occiput Posterior; ROA = Right Occiput Anterior; LOA = Left Occiput Anterior; ROP = Right Occiput Posterior; LOP = Left Occiput Posterior; ROT = Right Occiput Transeverse; LOT = Left Occiput Transverse (cephalic positions); RSA = Right Sacrum Anterior; LSA = Left Sacrum Anterior; RSP = Right Sacrum Posterior; LSP = Left Sacrum Posterior; RST = Right Sacrum Transeverse; LST = Left Sacrum Transverse (breech positions).

#### 2.1.2. Vibrotactile Experiment

Thirty-three healthy pregnant volunteers participated in the vibrotactile experiment. One participant, who only performed one session, was excluded during data acquisition due to unfavourable foetal position. Two further single sessions were excluded from analyses due to poor image quality or unfavourable foetal position in most trials (8 out of 10). Of the remaining 32 pregnant participants (mean age = 32.17 ± 0.45 years; mean BMI = 22.17 ± 0.36): 8 completed only one timepoint; 6 completed two timepoints, and 18 completed all three timepoints (*longitudinal sample*). A total of 74 ultrasound recording sessions were then entered in the full sample’s analyses: twenty-eight acquisitions collected at Tp1, twenty-four acquisitions collected at Tp2 and twenty-two acquisitions collected at Tp3 (see *Supplementary Materials, Table S2,* for a detailed description of the full sample).

The longitudinal sample for this experiment consisted of the eighteen participants (mean age 32.78 ± 0.92; BMI 21.98 ± 0.71; foetal gender: 8 males, 10 females) who performed all the recording sessions (i.e., Tp1, Tp2 and Tp3) with no drop-out, for a total of 540 single acquisitions (Table 2).

**Table 2.** Gestational age (GA) and foetal position across timepoints in the longitudinal Vibrotactile Task sample. Means GA are reported as mean days ± SEM and as weeks + days. Foetal presentation (cephalic vs breech) and counts of specific foetal head positions are reported for each timepoint.

| **Timepoint** | **range GA** | **mean GA** | **Foetal presentation** | **Foetal<br>position** |
|---|---|---|---|---|
| **Tp1** | 176-201 (d) | 186.72 ± 1.18 (d)<br>≈ **26+6 (w+d)** | Cephalic (11)<br>Breech (7) | OA (1); OP (2); LOA (2); ROP (2); LOT (4);<br>LSA (1); RST (2); LST (4); |
| **Tp2** | 215-242 (d) | 228.11 ± 1.86 (d)<br>**≈ 32+6 (w+d)** | Cephalic (18)<br>Breech (0) | OA (2); OP (1); LOA (6); ROP (2); LOP (3); ROT (1); LOT (3); |
| **Tp3** | 246-273 (d) | 256.50 ± 1.58 (d)<br>**≈ 36+6 (w+d)** | Cephalic (18)<br>Breech (0) | ROA (3); LOA (3); ROP (3); LOP (2); ROT (4); LOT (3); |

Foetal position: OA = Occiput Anterior; OP = Occiput Posterior; ROA = Right Occiput Anterior; LOA = Left Occiput Anterior; ROP = Right Occiput Posterior; LOP = Left Occiput Posterior; ROT = Right Occiput Transeverse; LOT = Left Occiput Transverse (cephalic positions); RSA = Right Sacrum Anterior; LSA = Left Sacrum Anterior; RSP = Right Sacrum Posterior; LSP = Left Sacrum Posterior; RST = Right Sacrum Transeverse; LST = Left Sacrum Transverse (breech positions).

### 2.2. Experimental Procedure

The same experimental procedure (Figure 1) was adopted for both the acoustic and vibrotactile tasks, which differed only in the type of stimulation (see *Experimental Stimuli*). The overall procedure comprised: (i) the assessment of the foetal position in the uterus, (ii) the collection of the foetal biometric measures, and (iii) the experimental task (with continuous ultrasound recording for each trial). Foetal heart rate (FHR) was measured before and after both the experimental condition (i.e., the experimental task containing sensory stimulations – iii) and the control condition (i.e., baseline ultrasound examination during biometric acquisition, without experimental stimulations– ii) (Figure 1A). Note that the order of the biometric measurement (ii) and the experimental task (iii) was counterbalanced across participants. Foetal behavioural responses acquired during the experimental were subsequently coded offline (see *2.2.2. Coding and evaluation*).

**Figure 1.**
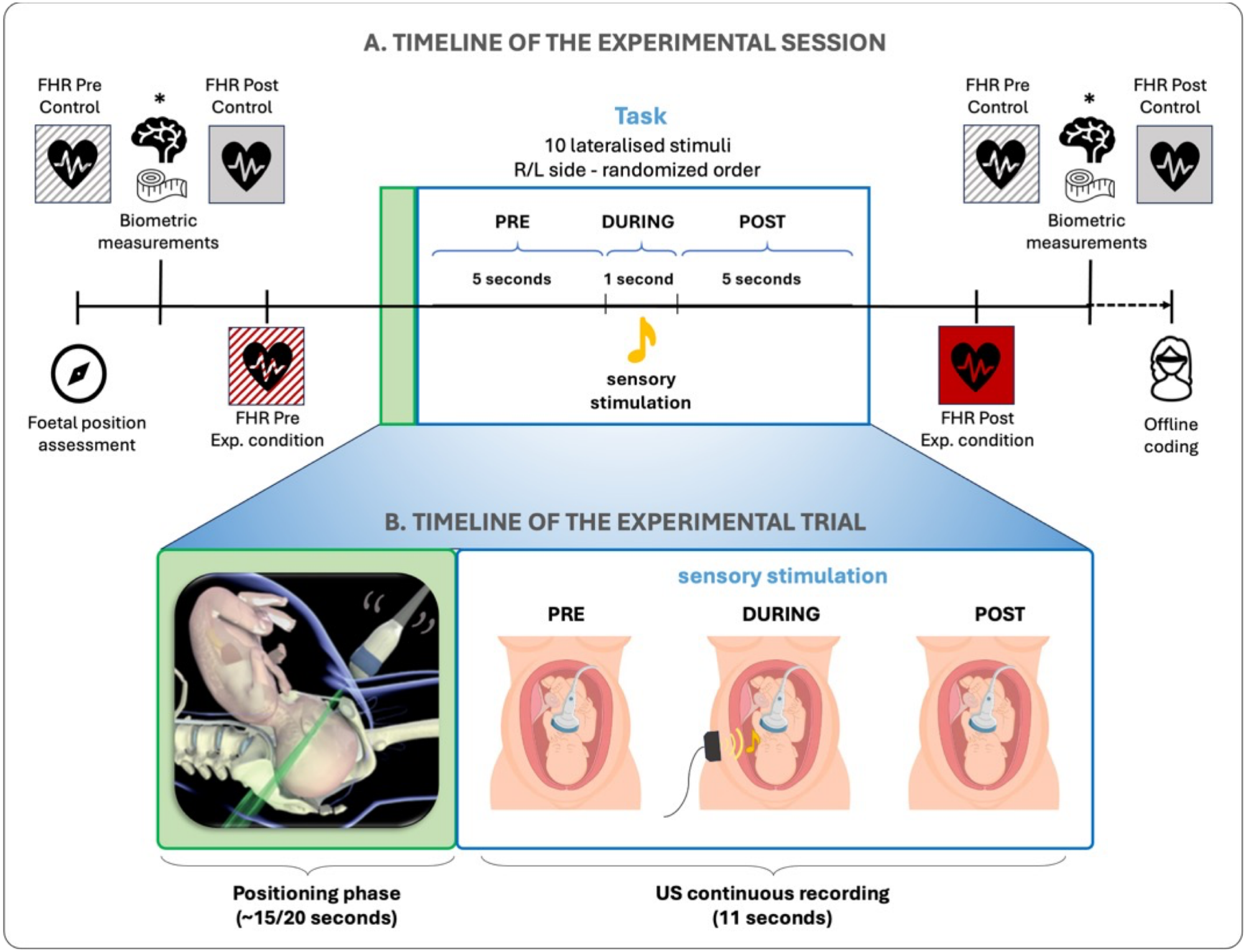
Experimental procedure. **A.** Timeline of each experimental session across tasks, with: the assessment of the foetal position in uterus; the foetal biometric measures*; the experimental task; the FHR measurements before and after both the task (i.e., experimental condition, in *red*), and the biometric measurements (i.e., control condition, in *grey*); the offline coding. *Note that biometric measurements and pre– and post-baseline FHR (in *grey*) where collected once per session but are shown both before and after the task for illustration. Biometrics were obtained at the beginning or end of the session, in a counterbalanced order to control for temporal confounds. **B.** Timeline for each trial across tasks, with: the positioning of the US probe at the correct recording plane; the recorded experimental trial including the pre-, during– and post-stimulation phase. The left-side acoustic stimulus condition is shown as an illustrative example of the *during* time window of the trial. According to the experiment, in each trial a single 1-s acoustic or vibrotactile stimulus was delivered, either to the left or to the right of the maternal abdomen during continuous US recording.

The experiments were conducted at the ultrasound unit of the Sant’Anna Hospital (Turin, Italy) in a dimly lit room, using a Samsung ultrasound machine with a frame rate of 30 Hz. During the 2D sonography, participants lay in a semi-recumbent supine position and were instructed to remain relaxed, still, and silent throughout the examination to minimize unintended stimulation to the foetus. As a preliminary step, foetal lie, presentation, and head position were assessed (Tables 1-2) to guide the placement of the stimulation devices. Depending on the task, acoustic or vibrotactile stimulation devices (see *2.2.1. Experimental stimuli*) were placed directly on the maternal abdomen, laterally with respect to the foetal head and held in place by the experimenter.

The experimental tasks included 10 trials (5 right– and 5 left-sided stimuli, pseudorandomized) while ultrasound videos were recorded (Figure 1B). Before each trial, the sonographer adjusted the probe (*positioning phase*) to obtain an optimal transverse (axial) view of the foetal head at the level of the orbits, typically via a ventral (suprapubic) approach (or higher, in the case of breech presentation). The resulting transorbital plane ensured simultaneous visualization of the head circumference, at least one orbit with a clearly identifiable eye-lens, and the nasion, which served as a spatial reference. Once the regions of interest (head and ocular structures) were properly visualized, ultrasound recording was initiated and synchronized with trial onset, which was controlled via a separate computer running E-Prime 3.0 software (Psychology Software Tools, http://www.pstnet.com) for stimulus delivery.

Each trial consisted of a 5-second baseline period without stimulation (pre), followed by a 1-second stimulation phase (during), and a 5-second post-stimulation period (post), yielding 11-second continuous video recordings (Figure 1B). The stimulation duration was deliberately kept short to facilitate the identification of stimulus-locked responses and to optimise the analysis of their directionality. To this purpose, across trials, stimuli were delivered either to the right or left side of the foetus according to a pseudorandom sequence.

Throughout each trial, foetal eye-lens and head movements were continuously monitored via 2D sonography. The operator was instructed to keep the probe as stable as possible during each recording. All ultrasound recordings were stored for the offline coding and subsequent evaluation of foetal eye-lens and head movements (see *2.2.2. Coding and evaluation*). Ultrasound single recordings were also accompanied by annotations documenting foetal head position and any positional changes occurring across trials. In cases of substantial movement (e.g., head displacement or reorientation), these events were noted during the positioning phase preceding each trial to allow the adjustment of both stimulation devices and US probe placement and ensure accurate offline coding.

At each experimental timepoint, standard foetal biometric measures were collected, including head circumference (HC), abdominal circumference (AC), and femur length (FL), along with more specific neurodevelopmental markers: diameter of the posterior ventricle (PVD), trans-cerebellar diameter (TCD), cortical width (CW), thalamic nuclei dimensions (ThN) and insular measures (anteroposterior insular length, API; insular depth, ID). Detailed descriptions are provided in the Supplementary Materials (*Biometrics and neuroanatomical measures*, see also *Tables 3s-4s*). To control for variability in stimulus transmission (e.g., differences in distance and impedance between the stimulation source and the foetal location), maternal abdominal thickness (from the skin to the uterine wall) was also measured (Reid et al., 2017; Ronga et al., 2025). However, abdominal thickness was not significantly correlated with the total number of eye or head movements during stimulation in either condition (acoustic: eye movements, r = –0.114, p = 0.414; head movements, r = –0.007, p = 0.960; vibrotactile: eye movements, r = –0.215, p = 0.119; head movements, r = –0.189, p = 0.171).

As an additional physiological measure, FHR was recorded through pulsed-wave (PW) Doppler ultrasound immediately before and after the sensory stimulation task. The PW Doppler sample volume (sample gate) was placed across the foetal heart to obtain a clear spectral Doppler waveform of cardiac activity, from which the ultrasound system automatically calculated FHR based on the interval between consecutive cardiac cycles. The FHR output was displayed as a numerical value expressed in beats per minute (bpm).

These measurements were used to assess potential long-lasting physiological modulations associated with the experimental stimulation (Gagnon et al., 1987). To account for the possibility that the ultrasound examination itself (e.g., probe pressure on the maternal abdomen) could influence FHR, baseline physiological measurements were also collected in a subsample of participants. Specifically, control FHR recordings were obtained before and after the biometric examination, which involved probe use of comparable pressure and duration, in the absence of experimental stimulations. To minimize potential temporal confounds (e.g., maternal relaxation over time or spontaneous changes in foetal activity), the order of the biometric examination relative to the experimental task was counterbalanced across participants.

Including preparation procedures (foetal position assessment and device placement), experimental trials, and physiological and biometric measurements, each session lasted approximately 35-40 minutes. The same procedure was repeated at all experimental timepoints.

#### 2.2.1. Experimental stimuli

Depending on the task, the experimental stimulation consisted of either a single sound or vibration generated as a digital 1-second waveform controlled through E-Prime 3.0 and delivered through one of the two transducers of the devices. The stimulation could occur randomly to the left or to the right with respect to the foetal head position previously assessed with US. Specifically, the stimulators’ placement was individually adapted according to foetal lie and head position to achieve the closest possible lateral positioning relative to the foetal head, typically with one transducer positioned on each side of the foetal head (Figure 2) and held in place by the experimenter through the entire experimental session.

**Figure 2.**
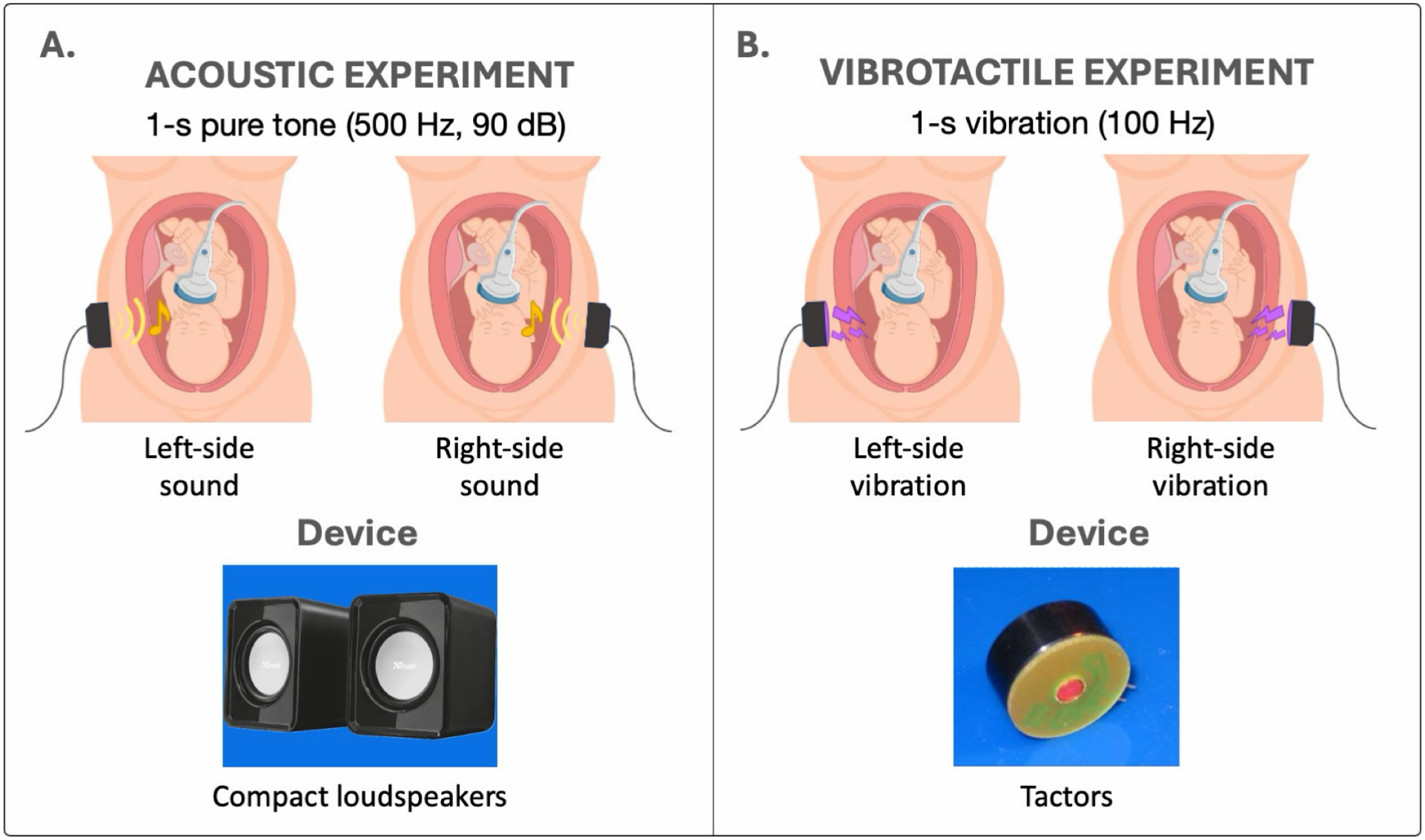
Experimental tasks and stimuli. **Top**. Schematic representation of the stimulation phase (during) for left– and right-sided trials in the acoustic (**A**) and vibrotactile (**B**) experiment. **Bottom**. Acoustic and the vibrotactile devices.

Based on the previous literature (see below) on foetal sensory development and preliminary testing in our lab, the final parameters for each type of experimental stimuli were chosen to maximize both their perception in utero and the distinction between the two sensory modalities.

#### Acoustic Stimuli

Acoustic stimulation consisted of a 1-s, 500 Hz pure tone presented at an intensity of 90 dB SPL.

The stimulus was delivered through two compact loudspeakers (Trust Compact Leto, 6.2 x 7.3 x 5.5 cm) positioned directly on the maternal abdomen (Figure 2A).

Stimulus parameters were selected considering both the foetal auditory sensitivity and the characteristics of sound transmission in the intrauterine environment. Indeed, externally generated sounds undergo frequency-dependent attenuation while traveling through the maternal abdominal wall, uterine tissues, and amniotic fluid. This transmission can be modelled as a low-pass filter, with higher frequencies being progressively reduced in amplitude, resulting in a predominance of low-frequency energy (< 500 Hz) at the foetal head (Ruben, 1992; Gerhardt & Abrams, 2000; Abrams & Gerhardt, 2000). Moreover, foetal hearing to pure tones increases in sensitivity with gestational age, with 27-week foetuses responding mainly to frequencies ranging between 250-500 Hz and exhibiting responsiveness to higher frequencies (e.g., 1000-3000 Hz) only starting from 29-31 weeks (Shahidullah & Hepper, 1994; Gerhardt & Abrams, 2000). Based on these considerations and on preliminary testing of different acoustic frequencies (100, 300, 500 Hz), a 500-Hz tone was selected as an appropriate stimulus frequency for eliciting foetal auditory responses while allowing the assessment of subtle eye and head movements.

#### Vibrotactile Stimuli

The vibrotactile stimulus consisted of a 1-s, 100 Hz vibration delivered using compact vibrotactile stimulators (i.e., tactors, Dancer Design, UK; Figure 2B) operated at maximum output amplitude and embedded within custom-made cases designed both to match the contact surface of the loudspeakers used in the acoustic task and protect the tactors ‘connections from the conductive gel employed in US.

The stimulus parameters were selected following preliminary testing of different frequencies and intensities with the device (100, 200, and 300 Hz). Higher-frequency vibrations were associated with a more noticeable airborne acoustic component, whereas 100 Hz provided an effective tactile stimulus while minimizing potential auditory contamination.

#### 2.2.2. Coding and evaluation

For each trial, foetal movements were analysed from ultrasound video sequences acquired continuously before, during, and after the stimulation and manually coded by two independent raters (see *Supplementary Materials, Inter-rater agreement*), who were blind to both the type of task (vibrotactile *vs*. acoustic stimulation) and the spatial location of the stimulus (right *vs*. left relative to the foetal head position). Video segmentation was performed using a custom Python script based on FFmpeg (version 7.1.1.; https://ffmpeg.org/). Each recording was divided into three temporal segments: 5 seconds before stimulation (pre), 1 second during stimulation (during), and 5 seconds after stimulation (post). Each segment was independently evaluated for the presence or absence of eye movements and head movements. Eye movements were defined as observable changes in lens position around the eyeball taking the nasion as a reference point and included slow, continuous trajectories and rapid, discrete (saccadic) shifts (Birnholz,1981, Donovan et al. 2020; Ronga et al., 2025). Head movements were defined as observable changes in head position or orientation relative to the surrounding anatomical structures (Reid et al., 2017). Each segment within each trial was then categorized, separately for movement marker (i.e., eye or head movements), as follows: MOV = presence of movement; NO MOV = absence of movement; NC = non-codable segment.

For segments classified as MOV, the frequency of movements (i.e., number of movements within each segment) and, when possible, their direction were additionally coded. Direction was coded as left or right with respect to the foetal head position, as assessed by ultrasound before stimulation. This reference frame was consistent with the experimental setup, in which stimulation was randomly delivered to the left or right side relative to the foetal head position. Movements that were not clearly directed to either side (i.e., directions not corresponding to the possible stimulus locations) were labelled as non-evaluable (NE). Importantly, during the offline coding of movement frequency and direction, raters remained blind to both the actual stimulus location and type. After completion of the coding procedure, the annotated data were re-associated with the experimental conditions (left *vs*. right stimulation) and task (vibrotactile vs. acoustic) for subsequent statistical analyses.

Inter-rater reliability was assessed using Cohen’s kappa coefficient (see Supplementary Materials).

## 3. Analyses

All analyses were conducted on three levels (behavioural, physiological, and biometrical) using an identical pipeline for both the acoustic and vibrotactile tasks, enabling direct comparison across sensory modalities.

First, behavioural analyses were conducted separately for each task, focusing on i) the time-normalized frequency of foetal movements (eye-lens’ and head’s) and ii) the movement directionality relative to stimulus location.

In a second level of the analyses (*see Between-modalities comparison*), stimulus-locked responses (*during*) were compared between the two longitudinal groups to assess differences across stimulation modalities (acoustic *vs.* vibrotactile).

Additional analyses were conducted at the physiological level, by comparing the pre-to-post changes in FHR between the experimental stimulations and the control condition (i.e., acquisition of the biometric measures).

Finally, biometric measures were examined in relation to gestational age to characterize foetal growth and neuroanatomical development across the third trimester. These measures were also collected to support the broader investigation of potential associations between neuroanatomical maturation and foetal responsiveness to external stimuli. Analyses directly addressing these associations are beyond the scope of the present study and will be conducted in future work.

### 3.1. Behavioural Responses

Firstly, behavioural analyses were performed on the full samples of foetuses for each of the sensory modality (acoustic, N=36; vibrotactile, N=32) and the movement marker (eye-lens and head). Secondly, developmental trajectories were examined in the longitudinal subsets of foetuses (acoustic, N=18; vibrotactile, N=18) assessed at all three third-trimester timepoints, allowing timepoint-specific patterns to be characterized for each marker.

#### 3.1.1. Movement Frequency

Foetal eye-lens and head movements were examined across three time windows (pre-, during-, and post-stimulation) within each trial, as defined in the experimental procedure and coding. Note that, a brief (1-second) stimulation was chosen to capture stimulus-locked responses and to optimise analyses on its directionality. Because these temporal segments differed in duration (pre = 5 s, stimulation = 1 s, post = 5 s), behavioural responses were normalized with respect to time to allow direct comparison across segments. Thus, for each participant, the movement frequency was expressed as the number of foetal movements per second (time-normalised movement frequency, *f_norm_*) calculated separately for each behavioural marker (*x:* eye-lens and head) and each temporal window (*i:* pre, during, post), by dividing the total number of observed movements by the total duration of all evaluable trials corresponding to that segment, according to the following formula:

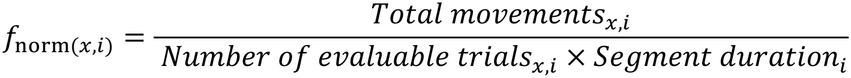

Time-normalized movement frequencies were then analysed separately for each behavioural marker and compared across the three time windows within each trial. This approach enables assessment of changes in foetal activity from baseline to stimulation and the post-stimulation period, and to determine whether sensory stimulation elicited systematic increases in movement frequency.

For the full samples, differences in behavioural responses across the three time windows were examined using Linear Mixed-effects Models (LMMs) fitted by restricted maximum likelihood (REML). Time Window (Pre-, During-, and Post-stimulation) was included as a fixed effect, while Participant was entered as a random intercept to account for repeated observations within foetuses.

Similarly, for the longitudinal samples, LMMs were employed and extended to include both Time Window (Pre-, During-, and Post-stimulation) and Timepoint (Tp1, Tp2, Tp3) as fixed effects, together with their interaction (Time Window × Timepoint interaction). This allowed us to assess whether the behavioural response across the three temporal windows remained stable or changed over the course of the third trimester. Participant was included as a random intercept to account for repeated measurements within foetuses.

Significant effects were further explored through Bonferroni-corrected post hoc comparisons, and estimated marginal means (EMM) are reported.

#### 3.1.2. Movement Directionality

To evaluate whether foetal movements were spatially aligned with the source of stimulation, directional analyses were conducted including only during-MOV segments containing clearly classifiable directional movements (leftward or rightward); NE movements were excluded. When multiple directional movements occurred within the same segment, only the first movement was considered.

Directional accuracy was defined as whether the movement direction matched the spatial location of the stimulus. Responses were classified as correct when movements were directed toward the stimulated side (i.e., rightward movements for right-sided stimulation and leftward movements for left-side stimulation) and as incorrect when directed to the opposite side. Because no *a priori* hypotheses concerned stimulus lateralization, left– and right-sided trials were combined to derive an overall measure of directional accuracy independent of stimulus side. The number of correct directional responses was then summed across subjects and timepoints and expressed as a proportion of all analysable directional movements. This proportion was compared against chance level (50%) using a binomial test. This approach allows assessing whether foetal movement direction was systematically aligned with stimulus location beyond what would be expected by chance.

#### 3.1.3. Between-modalities comparison (acoustic vs. vibrotactile)

In a second level of analysis, time-normalized frequencies of foetal movements *during* stimulation were compared between the two longitudinal groups to directly investigate differences in foetal responses to acoustic vs. and vibrotactile stimulation. Specifically, this analysis aimed to assess whether stimulus-locked responses varied according to sensory modality, behavioural maker, and gestational timepoint.

The analysis focused on movement frequencies *during* stimulation because first-level analyses revealed no significant differences between pre– and post-stimulation frequencies for any marker, timepoint, or group, suggesting comparable baseline activity (i.e., levels of movement activity before and after stimulation).

A LMM was fitted with Marker (eye and head), Timepoint (Tp1, Tp2 and Tp3) and Modality (acoustic and vibrotactile) as fixed effects, and Participant as random intercept. Main effects and interactions were examined to assess whether stimulus-locked responses varied across sensory modalities, behavioural markers, and timepoints.

Significant effects were further explored through Bonferroni-corrected post hoc comparisons, and estimated marginal means (EMM) are reported.

### 3.2. Physiological Responses

As additional analyses, we examined whether FHR was modulated by sensory stimulation relative to a control condition, and whether this modulation differed across sensory modalities and timepoints.

As described in the Methods (section *2.2., Experimental Procedure*), FHR was recorded immediately before and after each task (Experimental condition), as well as before and after a biometric ultrasound examination of comparable duration but without experimental stimulations (Control condition). This design allowed us to distinguish stimulation-related changes from potential effects of the ultrasound procedure itself (e.g., probe pressure) on FHR during the experimental tasks. Moreover, to account for potential time– or order-related fluctuations, the order of the biometric examination and the experimental task was counterbalanced across participants.

FHR data were analysed using a LMM, with Task (Acoustic *vs.* Vibrotactile), Condition (Experimental *vs* Control), Time Window (Pre *vs* Post), and Timepoint (Tp1, Tp2, Tp3) as fixed effects, and participants as a random intercept to account for repeated measurements within foetuses. Main effects and interactions were examined to assess pre-to-post FHR changes accounting for possible differences between sensory modalities, condition and gestational timepoints.

Note that these analyses were conducted on subsamples of eight participants per experiment (48 total sessions) with complete pre-post data for both experimental and control conditions across all timepoints, as physiological measurements before and after the biometric examination (Control) were introduced at a later stage of the study.

For completeness, analyses of pre/post changes in FHR during the Experimental condition in the larger longitudinal samples (N = 16) of both the acoustic and vibrotactile tasks (48 observations per each task) are reported in the Supplementary Materials, along with full samples’ analyses (80 observations for the acoustic task, and 68 observations for the vibrotactile task).

### 3.3. Biometric Measures and GA

To characterize foetal growth and neuroanatomical development across gestation, separate LMMs were fitted for each biometric and neuroanatomical measure (HC, AC, FL, CW, ThN, API and ID). For these analyses, data from the two experimental samples (acoustic and vibrotactile) were pooled to include only foetuses with complete longitudinal data across all three timepoints, regardless of experimental task (N=26). Each measure (in mm) was included as the dependent variable, with gestational age (GA, in days) as a fixed effect and Participant as a random intercept. For some neuroanatomical structures (i.e., API and ID), foetal position or insufficient image resolution at certain timepoints prevented accurate visualization of the structures, resulting in missing measurements and consequently smaller sample sizes for these models. The corresponding sample sizes are reported in the Results section. The fixed-effect coefficients for GA (β), representing the estimated change in each measure associated with a one-day increase in GA, are reported for each model.

## 4. Results

### 4.1. Acoustic Task Results

#### 4.1.1. Movement Frequency Results (Acoustic)

For the full sample analysis, a LMM was fitted for each marker to examine differences in time-normalized foetal movement frequency across the three stimulation windows (Pre-, During-, and Post-stimulation), with Time Window included as a fixed effect and participant identity as a random intercept. For both eye-lens (Figure 3A) and head movements (Figure 3B), a significant main effect of Time Window was observed (eye: F_(2, 210)_ = 10.50, *p* < 0.001; head: F_(2, 210)_ = 14.2, *p* < 0.001). Post hoc comparisons showed that movement frequency was significantly higher during stimulation (EMM ±SE movement/s, eye: 0.19 ±0.019; head: 0.11 ±0.011) as compared to both the pre-stimulation baseline (eye: 0.11 ±0.019; t_(208)_ = 4.37, *p* < 0.001; head: 0.04 ±0.011; t_(208)_ = 4.86, *p* < 0.001) and the post-stimulation period (eye_: 0_.13 ±0.019; t_(208)_ = 3.40, *p* = 0.002; head: 0.05 ±0.011; t_(208)_ = 4.31, *p* < 0.001), whereas no significant differences were found between the pre– and post-stimulation periods for either marker (both *p* = 1.00).

**Figure 3.**
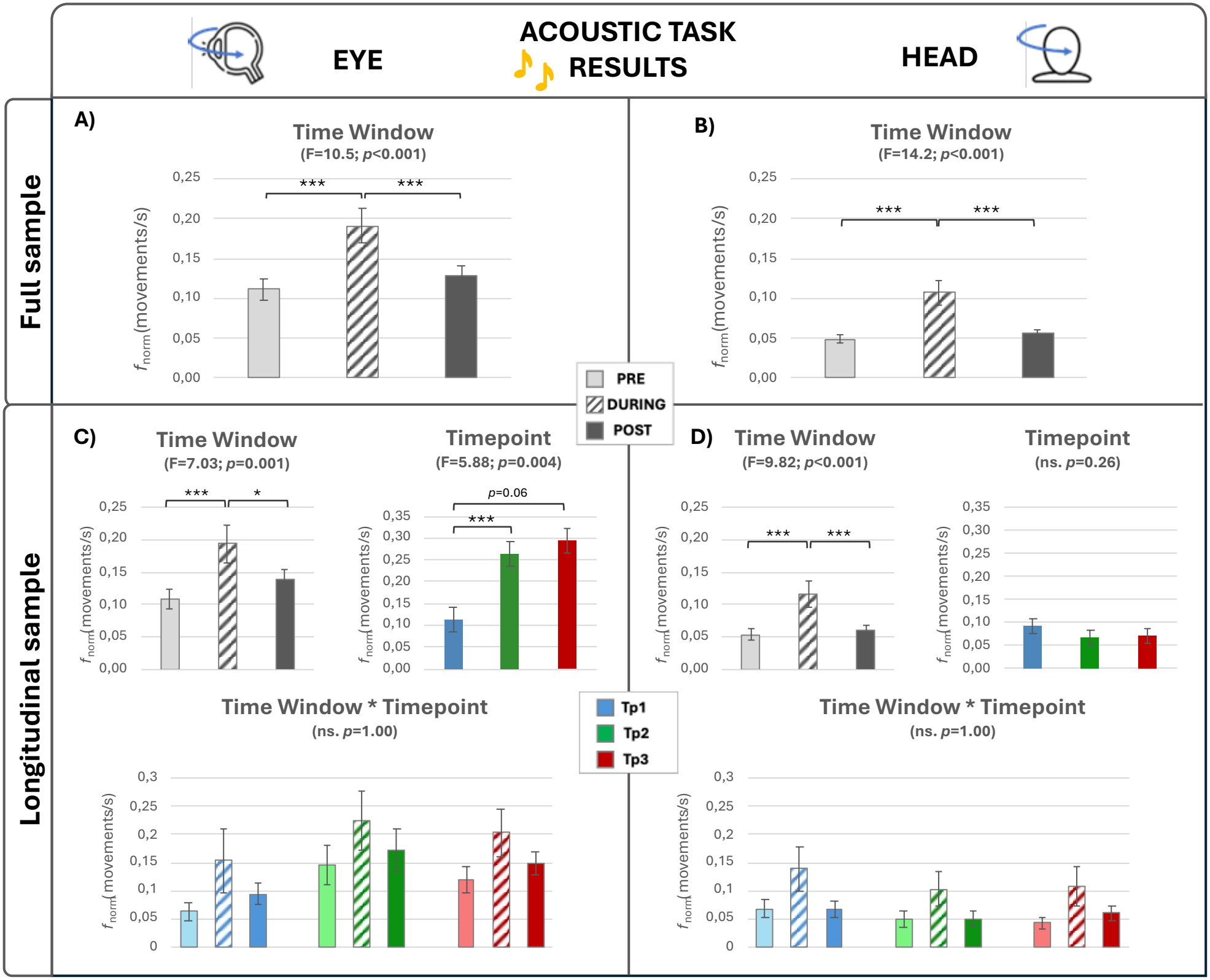
Movement frequency during the acoustic task. Mean time-normalized movement frequency (movements/s) of foetal eye-lens (left panels) and head (right panels) movements across the Pre– (light), During– (striped), and Post-stimulation (dark) windows. Panels **A-B** show the full sample results illustrating the Time Window effects. Panels **C-D** show the longitudinal sample (N=18) results, with the main effects of Time Window (left) and Timepoint (right), and their Interactions (bottom). Tp1 ≈ 27w GA (blue); Tp2 ≈ 32w GA (green); Tp3 ≈ 37w GA (red). Error bars indicate ± SEM. Significant pairwise comparisons are indicated: *p < 0.05; *** p < 0.01.

For the longitudinal analyses, LMMs were fitted for each marker, including Time Window (Pre-, During-, and Post-stimulation) and Timepoint (Tp1, Tp2, Tp3) as fixed effects, and with participants as a random factor. For eye-lens movements (Figure 3C), a significant main effect of Time Window was again observed (F_(2, 136)_ = 7.03, *p* = 0.001), with higher movement frequency during acoustic stimulation (0.19 ±0.028) as compared to both the pre-stimulation baseline (0.11 ±0.028; t_(136)_ = 3.68, *p* < 0.001) and the post-stimulation period (0.14 ±0.028; t_(136)_ = 2.45, *p* = 0.047), while no difference was found between the pre– and post-stimulation periods (*p* = 0.657). The analysis also revealed a significant main effect of Timepoint (F_(2, 136)_ = 5.88, *p* = 0.004). Overall eye-lens movement frequency increased at both Tp2 (0.18 ±0.028) and Tp3 (0.16 ±0.028) as compared to Tp1 (0.10 ± 0.028), even if only the first comparison reached a significant level (t_(136)_ = 3.35, *p* = 0.003) while the second showed a trend for statistical significance (t_(136)_ = 2.31, *p* = 0.06). No significant difference was found between Tp2 and Tp3 (*p* = 0.89). Importantly, no Time Window × Timepoint interaction was observed (F_(4, 136)_ = 0.01, *p* = 1.00), indicating that the acoustic stimulation-related increase in eye-lens movements remained relatively stable across the third trimester.

Similarly, head movements (Figure 3D) showed a significant main effect of Time Window (F_(2, 136)_ = 9.82, *p* < 0.001). As observed for eye-lens movements, higher foetal head movement frequency was found during stimulation (0.12 ±0.016) than during both pre– (0.05 ±0.016; t_(136)_ = 4.02, *p* < 0.001) and post-stimulation (0.06 ±0.016; t_(136)_ = 3.63, *p* = 0.001), while no difference was observed between pre– and post-stimulation (*p* = 1.00).

In contrast to eye-lens movements, which increased with foetal maturation, overall head movement frequency did not vary significantly across the three timepoints (F_(2, 136)_ = 1.37, p = 0.258). Instead, in a similar fashion, no Time Window x Timepoint interaction was observed (F_(4, 136)_ = 0.15, p = 0.96), indicating that the stimulus-related head movement frequency did not differ significantly across timepoints. Nevertheless, qualitative inspection of the data suggested opposite temporal trends for the two markers, with stimulus-locked ocular responses showing an apparent increase with GA, whereas head movements showed an apparent decrease across timepoints.

#### 4.1.2. Movement Directionality Results (Acoustic)

To assess whether foetal movements were directionally aligned with stimulus location, the proportion of correct directional responses across all the analysable during-MOV trials was compared against chance level (50%) using binomial tests.

In the full sample, eye-lens movements showed above-chance directional accuracy (Figure 4A; correct responses, 59.5%; binomial test, *p* = 0.028), indicating a preferential eye orientation toward the source of stimulation. In the longitudinal sample, the same analysis showed a similar alignment to the stimulus location with an above-chance trend in directional accuracy (Figure 4C; correct responses, 58.9%; binomial test, *p* = 0.07). In contrast, head movements did not differ significantly from chance level in either the full sample (Figure 4B; correct responses, 40.4%; binomial test, *p* = 0.93) or the longitudinal sample (Figure 4D; correct responses, 39.7%; binomial test, *p* = 0.96).

**Figure 4.**
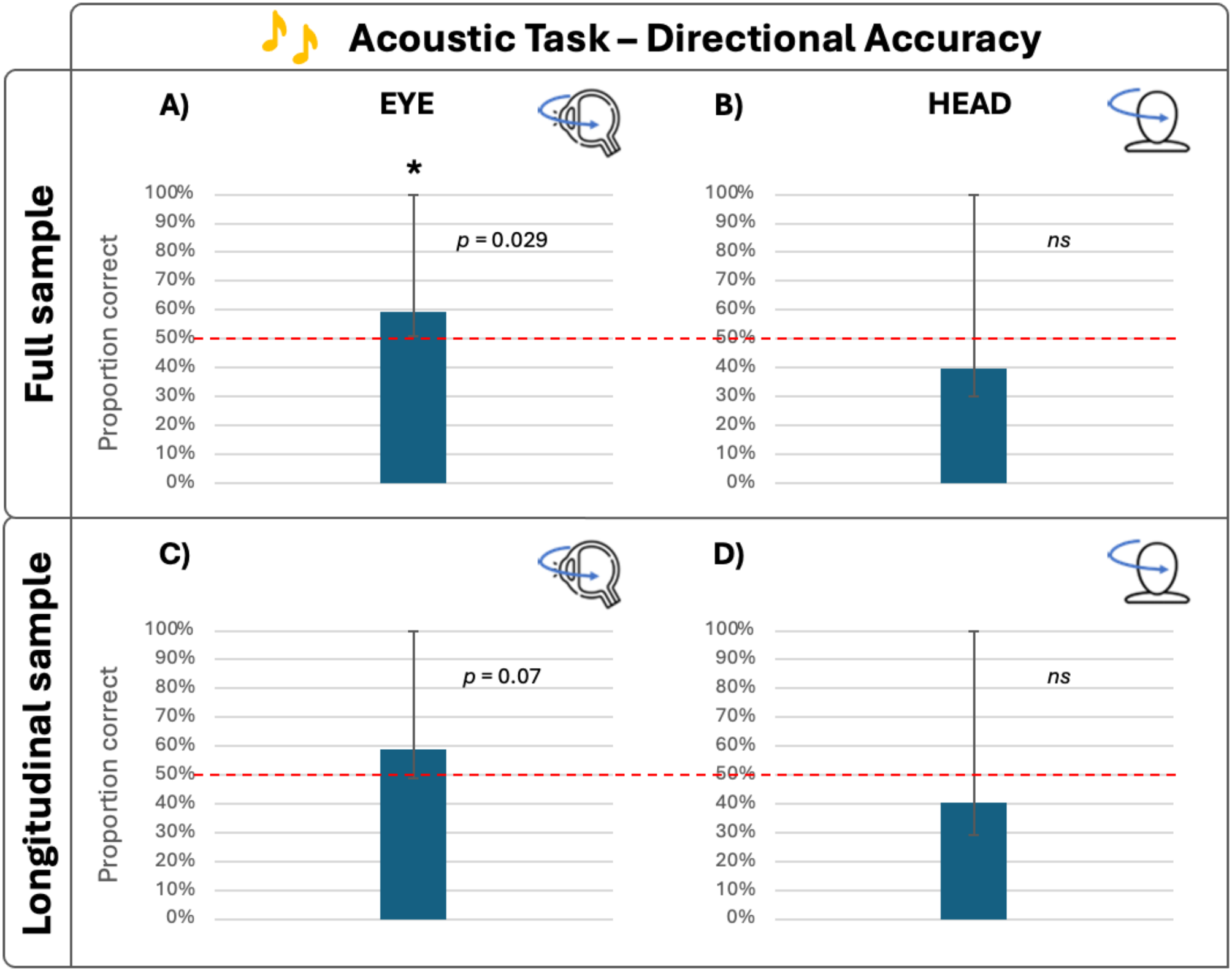
Directional accuracy during the acoustic task. Proportion of correct directional responses in the full sample (**top**) and longitudinal sample (**bottom**) for both eye-lens movements (**A, C**) and head movements (**B, D**). Bars represent the aggregated proportion of correct directional responses across all analysable during-MOV trials. Error bars indicate 95% binomial confidence intervals. The red dashed horizontal lines mark chance performance (50%). Values above chance indicate a tendency for foetal movements to align with stimulus location. *p < 0.05

### 4.2. Vibrotactile Task Results

#### 4.2.1. Movement Frequency Results (Vibrotactile)

In line with the Acoustic Task, behavioural results from the Vibrotactile Task, expressed as time-normalized movement frequencies and analysed using LMMs, showed significant main effects of Time Window for both eye-lens and head movements.

Specifically, the analyses on the full sample revealed a significant main effect of Time Window for both eye-lens (Figure 5A; F_(2, 192)_ = 11.7, *p* < 0.001) and head movements (Figure 5B; F_(2, 192)_ = 35.2, *p* < 0.001). Post hoc comparisons confirmed that foetal movement frequency was significantly higher during the vibrotactile stimulation (eye: 0.28 ±0.022; head: 0.23 ±0.018) than during both the pre-stimulation baseline (eye: 0.16 ±0.022, t_(190)_ = 4.27, *p* < 0.001; head: 0.05 ±0.018, t_(190)_ = 7.83, *p* < 0.001) and the post-stimulation period (eye: 0.17 ±0.022, t_(190)_ = 4.1, *p* < 0.001; head: 0.08 ±0.018, t_(190)_ = 6.51, *p* < 0.001), whereas no significant differences were found between the pre– and post-stimulation periods for either marker (both *p* = 1.00).

**Figure 5.**
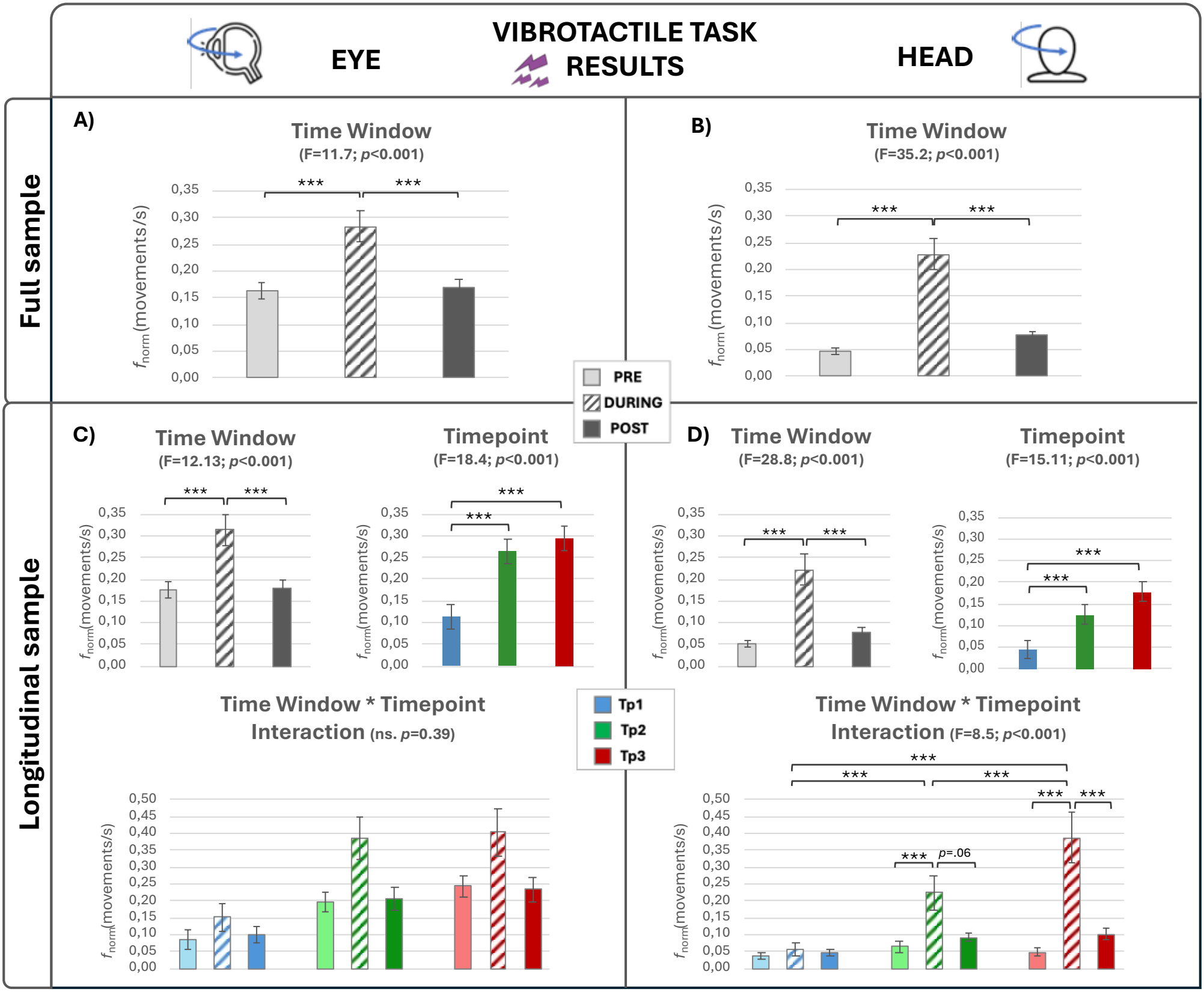
Movement frequency during the vibrotactile task. Mean time-normalized movement frequency (movements/s) of foetal eye-lens (left panels) and head (right panels) movements across the Pre– (light), During– (striped), and Post-stimulation (dark) windows. Panels **A-B** show the full sample results illustrating the Time Window effects. Panels **C-D** show the longitudinal sample (N=18) results, with the main effects of Time Window (left) and Timepoint (right), and their Interactions (bottom). Tp1 ≈ 27w GA (blue); Tp2 ≈ 32w GA (green); Tp3 ≈ 37w GA (red). Error bars indicate ± SEM. Significant pairwise comparisons are indicated: *p < 0.05; *** p < 0.01.

Longitudinal analyses yielded partially different patterns, particularly for the head movements.

As observed in the acoustic task, eye-lens movements (Figure 5C) showed a significant main effect of Time Window (F_(2, 136)_ = 12.13, *p* < 0.001), with higher movement frequency in the during (0.31 ±0.028) than in both the pre (0.18 ±0.028, t_(136)_ = 4.34, *p* < 0.001) and the post (0.18 ±0.028, t_(136)_ = 4.19, *p* < 0.001) time windows, while no differences were found between the two baselines (i.e., pre– and post-stimulation; *p* = 1.00). Similarly to the acoustic task, a significant main effect of Timepoint (F_(2, 136)_ = 18.40, *p* < 0.001) was found, reflecting a progressive increase in overall eye-lens movement frequency across gestation, with higher frequencies at Tp2 (0.23 ±0.02) and Tp3 (0.29 ±0.02) compared with Tp1 (0.11 ±0.02; Tp2 *vs*. Tp1: t_(136)_ = 4.71, *p* < 0.001; Tp3 *vs*. Tp1: t_(136)_ = 5.66, *p* < 0.001), whereas Tp2 and Tp3 did not differ (*p* = 1.00). Consistent with the acoustic findings, no Time Window × Timepoint interaction was observed (F_(4, 136)_ = 1.04, *p* = 0.39), indicating that the stimulation-related increase remained stable across timepoints.

Head movements (Figure 5D) also showed a significant main effect of Time Window (F_(2, 136)_ = 28.8, *p* < 0.001), with greater movement frequency during (0.22 ±0.021) than in both the pre (0.05 ± 0.021, t_(136)_ = 7.10, *p* < 0.001) and the post (0.08 ±0.021, t_(136)_ = 5.88, *p* < 0.001) time windows, without significant differences between the two baseline periods (*p* = 0.68). In contrast to the acoustic task, both a significant main effect of Timepoint (F_(2, 136)_ = 15.11, *p* < 0.001) and a significant Time Window × Timepoint interaction (F_(4, 136)_ = 8.49, *p* < 0.001) were observed. Post hoc comparisons for the main effect of Timepoint indicated that overall head movement frequency increased from Tp1 (0.04 ±0.021) to both Tp2 (0.13 ±0.021; p = 0.003) and Tp3 (0.18 ±0.021; p < 0.001). The interaction further revealed a progressively stronger stimulation-related increase across gestation, with the During-Pre difference becoming significant at Tp2 (p = 0.009) and further increasing at Tp3 (p < 0.001). Specifically, head movements frequency during stimulation increased progressively across all three timepoints, with significantly higher values at Tp3 (0.39 ± 0.03) compared with both Tp1 (0.06 ± 0.03, p < 0.001) and Tp2 (0.22 ± 0.03, p = 0.004). A significant increase was also observed between Tp2 and Tp3 (p = 0.006), confirming a gradual increase in stimulus-locked movement frequency throughout gestation.

#### 4.2.2. Movement Directionality Results (Vibrotactile)

Following the directional effects observed for the acoustic task, the same analysis was performed for vibrotactile stimulations. In contrast to the acoustic experiment, no above-chance directional accuracy was observed for either eye-lens or head movements. In the full sample, eye-lens movements (correct responses, 51.5%; binomial test, p = 0.4) and head movements (correct responses, 53.2%; binomial test, p = 0.25) did not differ from chance level. The same pattern was observed in the longitudinal sample for eye-lens movements (correct responses, 51.9%; binomial test, p = 0.38) and head movements (correct responses, 53.9%; binomial test, p = 0.24).

### 4.3. Between-Modality Differences

To further investigate differences in foetal behavioural responses to different types of sensory stimulation, this second-level analysis focused on the stimulus-locked responses (i.e., time-normalized movement frequencies *during* stimulation) in the two longitudinal samples of foetuses involved in either the acoustic or vibrotactile experiment. Specifically, we aimed to directly assess whether these responses differed between sensory modalities and behavioural markers (eye-lens and head movements), and whether their patterns changed across gestation.

The analysis revealed a significant main effect of Marker (F_(1, 170)_ = 9.69, *p* = 0.002, Figure 6A), with eye-lens movements (0.25 ± 0.023) being more frequent that head movements (0.17 ± 0.023) across conditions and timepoints. Results also showed a significant main effect of Modality (F_(1, 34)_ = 9.42, *p* = 0.004, Figure 6B) highlighting overall substantially higher movement frequencies during vibrotactile (0.27 ± 0.026) as compared to acoustic (0.16 ± 0.026) stimulation, and a main effect of Timepoint (F_(2, 170)_ = 11.03, *p* < 0.001, Figure 6C), with an overall increase in movement frequency during the stimulations across gestation. Specifically, significantly more movements at Tp2 (0.24 ± 0.026) than at Tp1 (0.13 ± 0.026; t_(170)_ = 3.32, *p* < 0.001), and at Tp3 (0.28 ± 0.026) that at Tp1 (t_(170)_ = 4.54, *p* < 0.001) were observed. Interestingly, the analysis showed a significant Modality x Timepoint interaction (F_(2, 170)_ = 9.39, *p* < 0.001, Figure 6D) indicating that the overall increase in movement frequency across gestation was primarily driven by the vibrotactile modality. In this group, stimulus-locked responses increased significantly from Tp1 (0.10 ± 0.038) to the subsequent timepoints (Tp2: 0.31 ± 0.038, Tp3: 0.40 ± 0.038; Tp1 *vs*. Tp2: t_(170)_ = –4.32, *p* < 0.001; Tp1 *vs*. Tp3: t_(170)_ = –6.23, *p* < 0.001), whereas no comparable temporal pattern was observed in the acoustic group. No other significant interactions were observed.

**Figure 6.**
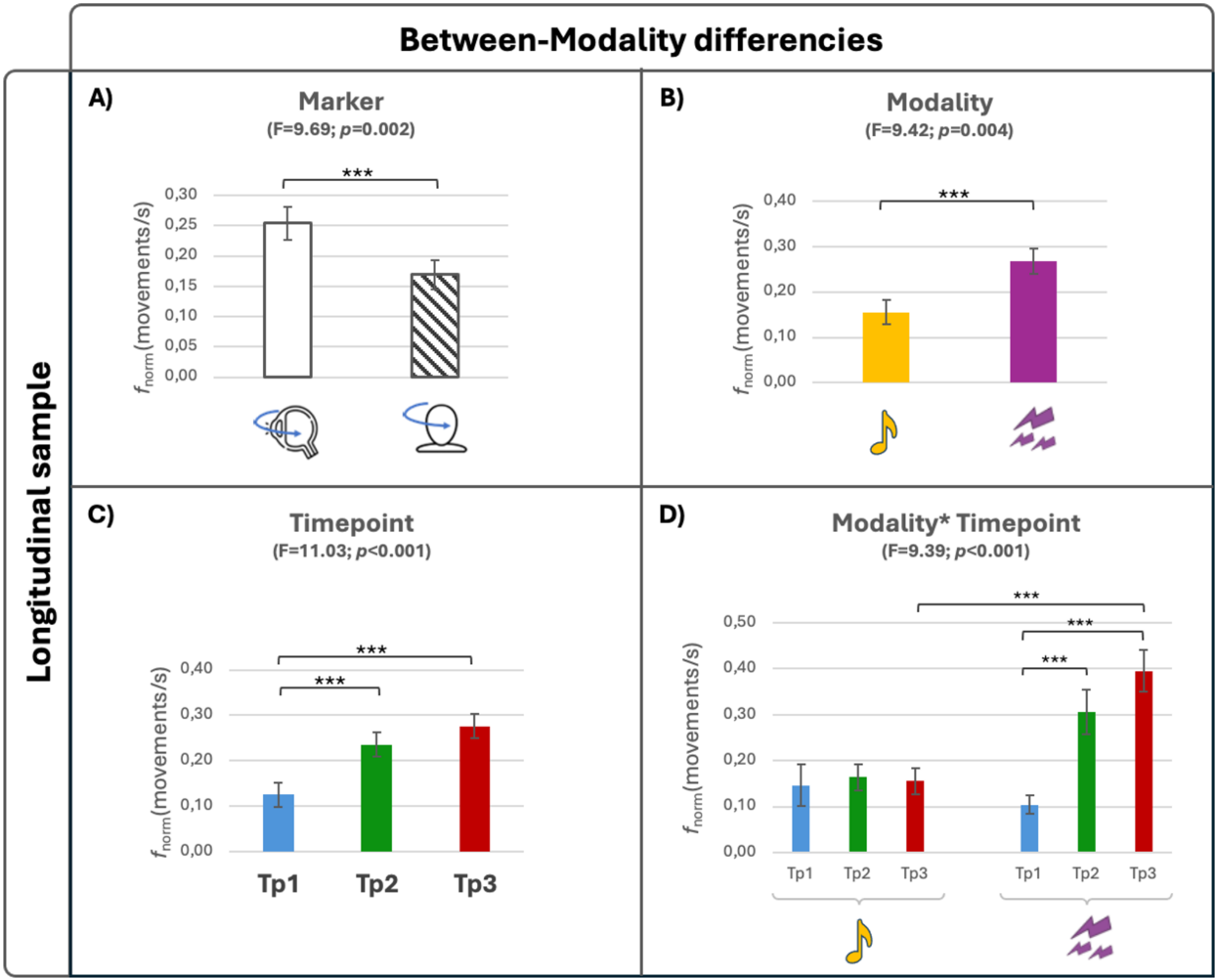
Comparison of the stimulus-locked responses between modalities. Mean time-normalized movement frequency (movements/s) during stimulations in the longitudinal samples. **A.** Main effect of Marker, with overall eye-lens (empty) and head (stripped) movements. **B.** Main effect of Modality, with overall foetal responses during stimulus delivery in the acoustic (yellow) and the vibrotactile (purple) experiment. **C.** Main effect of Timepoint, with overall foetal responses at Tp1 (blue), Tp2 (green), and Tp3 (red). **D.** Modality x Timepoint interaction. Error bars indicate ± SEM. Significant pairwise comparisons are indicated: *** p < 0.01

### 4.4. Physiological Results

For the physiological measures, a LMM was fitted to examine changes in FHR as a function of the Task (Acoustic *vs.* Vibrotactile), Condition (Experimental *vs.* Control), Time Window (Pre *vs.* Post), and Timepoint (Tp1, Tp2, Tp3), with participants included as a random intercept.

The analysis revealed a significant main effect of Time Window (F(1, 154) = 4.68, *p* = 0.032), with higher FHR values in the Post compared to the Pre window (Figure 7A). Importantly, results also showed a significant Condition × Time Window interaction (F_(1, 154)_ = 9.90, *p* = 0.002), indicating that the pre-to-post change in FHR differed between the Experimental and Control condition (Figure 7B). Bonferroni-corrected post hoc comparisons showed that a significant increase in FHR form Pre (EMM ±SE: 142 ± 2.13 bpm) to Post (152 ± 2.13 bpm) was observed in the in the Experimental condition (*t*_(154)_ = –3.76, *p* = 0.001), but not in the Control condition (Pre:147 ± 2.13 *vs. P*ost: 146 ± 2.13 bpm; *p* = 1.00).

**Figure 7.**
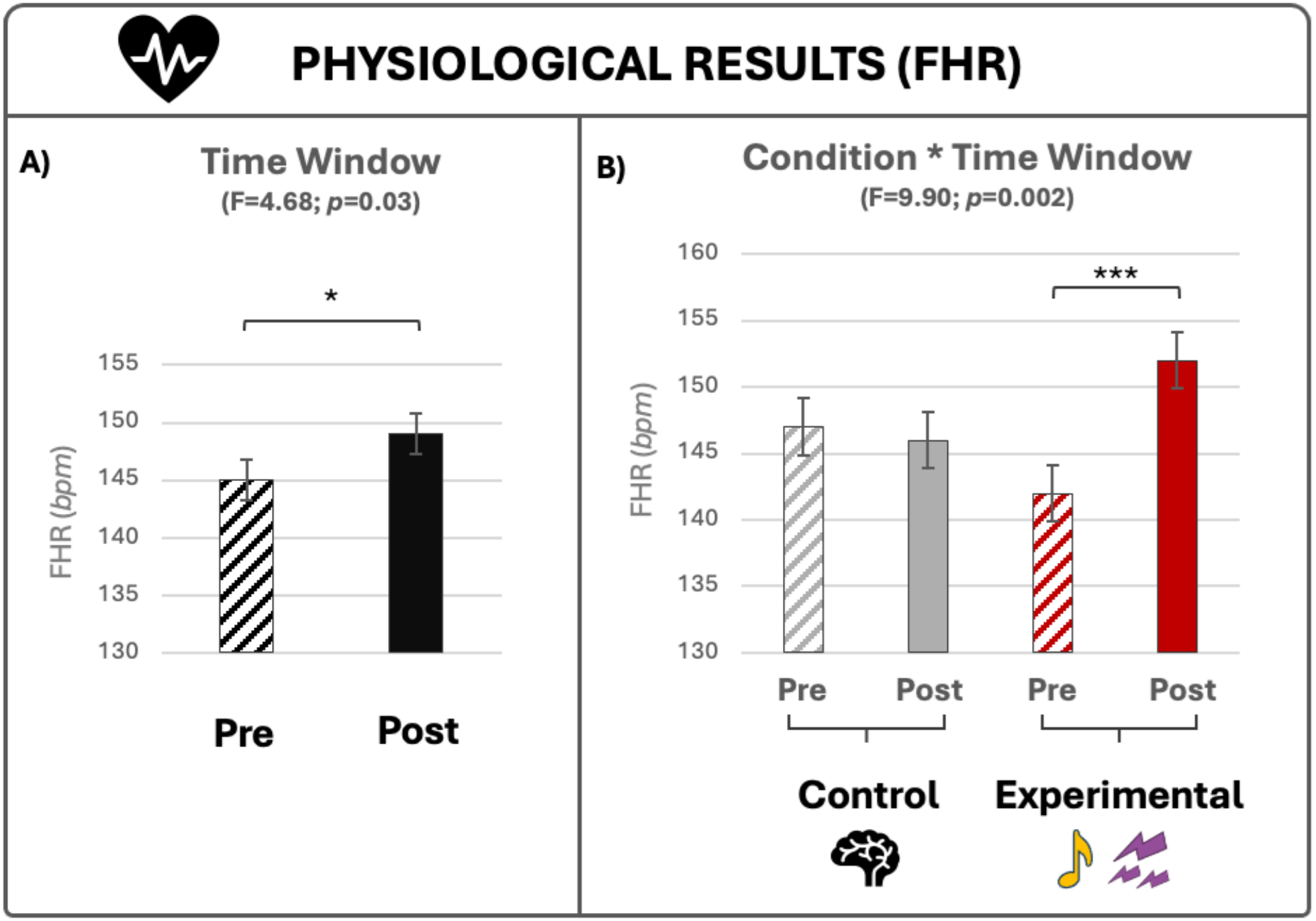
Foetal Heart Rate (FHR) results. **A.** Main effect of Time Window. Bars represent Estimated marginal means (EMMs ± SEM) with overall Pre (stripped) *vs.* Post (solid) FHR. **B.** Condition × Time Window interaction, comparing pre-to-post FHR changes between the Control (grey) and the Experimental (red) condition. FHR is expressed in beats per minute (bpm). Error bars indicate ± SEM. Significant pairwise comparisons are indicated: * p < 0.05; *** p < 0.01.

No significant main effects or additional interactions involving Task or Timepoint emerged, indicating that the observed changes in FHR were not modulated by the type of stimulation and did not significantly differ across timepoints.

### 4.5. Association Between Biometric Measures and GA

To characterize foetal growth and neuroanatomical development across the third trimester of gestation, separate LMMs were fitted for each biometric and neuroanatomical measure in the overall longitudinal sample, comprising foetuses assessed at all three timepoints (N=26). The statistical results are summarized in Table 3, which reports the estimated regression coefficients (β), 95% confidence intervals (CIs), and p values for each measure. The β coefficient represents the estimated change in each measure associated with a one-day increase in GA, expressed in millimetres per day (mm/day).

**Table 3.** Associations between gestational age and biometric and neuroanatomical measures in the overall longitudinal sample. Table reports the results of separate LMMs fitted for each biometric and neuroanatomical structure in the pooled sample of fetuses assessed at all three timepoints (N=26). GA (in days) was included as a fixed effect, and Participant was included as a random intercept. The N column indicates the number of participants included in each model, with missing data for API (n=2) and ID (n=3). Values are reported as unstandardized regression coefficients (β), 95% confidence intervals (CIs), and *p-*values. * p < 0.05, ** p < .01, and ***p < .001. HC, head circumference; AC, abdominal circumference; FL, femur length; PVD, posterior ventricular diameter; TCD, transcerebellar diameter; ThN, thalamic nuclei; CW, cortical width; API, anteroposterior insular length; ID, insular depth.

| **Structure** | **N** | **β (mm/day)** | **95% CI** | **p-value** |
|---|---|---|---|---|
| **HC** | 26 | 1.07 | [1, 1.14] | <0.001 *** |
| **AC** | 26 | 1.44 | [1.36, 1.52] | <0.001 *** |
| **FL** | 26 | 0.29 | [0.27, 0.31] | <0.001 *** |
| **PVD** | 26 | -0.01 | [-0.02, -0.01] | 0.001 ** |
| **TCD** | 26 | 0.25 | [0.23, 0.27] | <0.001 *** |
| **ThN** | 26 | 0.06 | [0.04, 0.08] | <0.001 *** |
| **CW** | 26 | 0.09 | [0.07, 0.10] | <0.001 *** |
| **API** | 24 | -0.04 | [-0.06, -0.02] | 0.002 ** |
| **ID** | 23 | 0.02 | [0.01, 0.04] | 0.012 * |

Most biometrics and neuroanatomical structures showed statistically significant positive associations with GA, indicating that their values tended to increase as gestation progressed (see Figure 8), consistent with previously reported foetal growth and brain development trajectories (Papageorghiou et al., 2014; Napolitano et al., 2020). For example, the estimated coefficient for the head circumference (HC) was 1.07 mm/day, corresponding to an estimated increase of approximately 1.07 mm in HC for each additional day of GA. In contrast, posterior ventricular diameter (PVD) and the anteroposterior insular length (API) showed statistically significant negative associations with GA, indicating that their values tended to decrease as gestation progressed, in line with the anatomical configuration of these structures and their developmental changes described along gestation (Napolitano et al., 2020; Chen et al., 2017).

**Figure 8.**
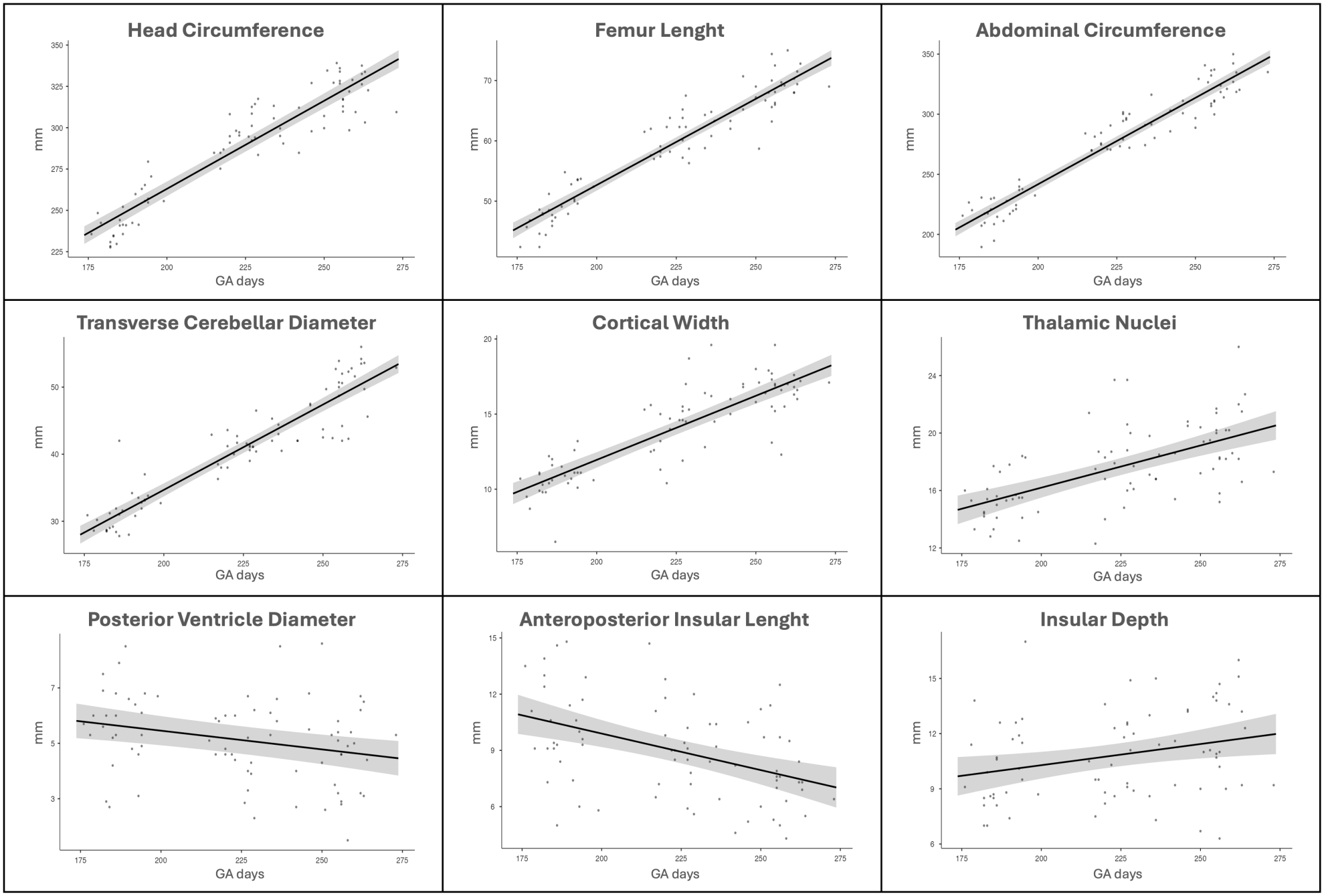
Relationships between gestational age and biometric and neuroanatomical measures. Scatterplots show the observed biometric and neuroanatomical measurements (in mm) as a function of gestational age (in days). Lines represent the model-estimated fixed effects of gestational age from separate linear mixed-effects models, with participant identity included as a random intercept to account for the longitudinal structure of the data; shaded bands indicate 95% confidence intervals.

## 5. Discussion

In the present study, we adopted a longitudinal, multimodal and multi-measure approach to investigate foetal responsiveness to external stimulation across late gestation. Specifically, we examined whether foetal eye-lens and head movements, tracked with 2D ultrasound, respond in a stimulus-driven way to two non-visual sensory modalities: acoustic and vibrotactile stimulations. These behavioural responses were characterised in terms of both their temporal dynamics (i.e., movement frequency) and directional accuracy (i.e., movement’s direction congruency with the position of the stimulus), allowing us to investigate not only the occurrence but also the orientation of foetal motor responses to both sounds and vibrations across different gestational timepoints. Behavioural measures were also complemented by the assessment of physiological responses, indexed by foetal heart rate (FHR). By combining these motor and physiological assessments, we aimed to provide a comprehensive characterisation of the development of sensory processing in uterus.

First, in both experiments and for both markers we systematically observed higher movement frequencies during stimulation that in the period before and after it (Figure 3A-C and Figure 5A-C). The responses are therefore temporally tied to the stimulus and cannot be explained by fluctuations of spontaneous activity. This extends to acoustic and vibrotactile stimulation the approach previously used with visual stimuli (Reid et al., 2017; Donovan et al., 2020; Ronga et al., 2025), and it supports the use of eye-lens and head movements as reliable markers of foetal responses beyond the visual modality. Moreover, the simultaneous investigation of these two markers across acoustic and vibrotactile stimulation offers a first systematic longitudinal comparison of foetal motor responses across non-visual sensory modalities.

With regard to foetal ocular responses to external sensory stimulation, to our knowledge, only one previous study has investigated this aspect with non-visual stimuli. Birnholz and Benacerraf (1983) employed an electronic artificial larynx placed on the maternal abdomen to deliver trains of vibroacoustic stimulations to foetuses between 16– and 32-weeks GA. They observed blink reflexes, first elicited at 24-25 weeks GA and becoming more frequent after 28 weeks GA. This pioneering work provided evidence that foetal ocular responses to external stimulation can be detected from relatively early GA. However, the study focused on reflexive blinking (auropalpebral reflex, APR) in response to combined acoustic and tactile stimulation, rather than on stimulus-related orienting movements of the foetal eye-lenses. The use of a combined stimulation did not allow the contributions of the two sensory modalities to be examined separately. Furthermore, the coronal and midsagittal ultrasound acquisition planes employed to observe the APR differed from the approach adopted in the present study, which enabled the detection of the more complex eye movements and the tracking of their directional accuracy. Thus, while previous evidence was limited to reflexive ocular responses, our findings extend this literature by demonstrating stimulus-related changes in both their frequency and directional orientation and, importantly, examined also the relationship between ocular and head movements, thus providing a broader characterization of the foetal motor orienting.

The two behavioural markers examined in our study show broadly similar results, although some differences across gestational ages. The second level between-modality analysis on stimulus-locked responses provides a more informative comparison. In the longitudinal samples, regardless of modality, eye movements were overall more frequent than head movements (0.25 vs 0.17; Figure 6A). This finding is in line with previous observations in response to visual stimulation. For instance, Ronga et al., (2025) reported an average of three eye movements (out of five) in response to face-like configurations, whereas Reid et al., (2017), focusing on head movements, observed an average of 1.03 head turns (out of five) directed towards similar light stimuli. Taken together, these findings suggest that eye-lens movements may represent a particularly sensitive behavioural marker of foetal responses to external stimulation pertaining to different sensory modalities. This interpretation is further supported by the directional analysis of the present study: whereas eye movements in response to acoustic stimulation were accurately oriented towards the actual source more than chance, head movements did not show a comparable directional pattern. Thus, although both markers captured stimulus-related changes, eye movements may be especially informative when the aim is to investigate the directional component of the foetal responses.

Beyond the comparison between behavioural markers, the present study also provides a direct comparison of foetal responses across the two non-visual sensory modalities. Comparative investigations of foetal responses across different senses remain remarkably scarce in the prenatal literature. Marx and Nagy (2015) provide the only previous study directly comparing foetal motor responses to acoustic and tactile stimulation but adopting an ecological oriented approach in which maternal voice and abdominal touch were used as stimuli. They found different motor patterns across the two modalities, with fewer arm and head movements to maternal voice and more arm, head and mouth movements in response to the mother’s touch. The findings of selective responses to external acoustic and tactile stimuli are broadly consistent with the modality-related differences observed in the present study. However, the two studies differ in several important methodological aspects. In Marx and Nagi’s study, stimuli were longer in duration and more complex and variable, and the behavioural measures included arm, head and mouth movements, as well as hand-to-body contact and crossed-arm postures. These gross motor behaviours were observed using 3D ultrasound, which provides higher spatial resolution but lower temporal resolution than 2D ultrasound (Ronga et al., 2025). Accordingly, the study focused on movement frequency during a long-lasting (3-minutes) continuous stimulation rather than on the temporal dynamics of the foetal event-related responses to individual (1-second) stimuli. Furthermore, the stimuli were delivered by the mother and were therefore difficult to standardise. By contrast, our protocol used experimentally controlled, discrete acoustic and vibrotactile stimulation and, although offering less ecological validity, enabled a more fine-grained assessment of both fine and gross foetal movements in relation to individual stimulation events. This design allowed us not only to examine how responses to different non-visual modalities changed across gestation, while reducing variability in stimulus delivery, but also to investigate additional aspects of the motor response pattern.

Our results revealed clear differences in the frequency and developmental trajectory of prenatal motor responses. Overall, vibrotactile stimulation elicited almost twice as many foetal movements as acoustic stimulation (Figure 6B), although this difference was not apparent at the earliest timepoints. While the overall frequency of movements increased with gestational age (Figure 6C), the significant Modality x Timepoint interaction indicated that this developmental change was driven by the vibrotactile experiment (Figure 6D). In contrast to the acoustic condition, in which foetal responsiveness remained relatively stable throughout the third trimester, responses to vibrotactile stimulation increased progressively, almost tripling from Tp1 to Tp2 and reaching approximately four times the Tp1 levels at Tp3. Moreover, the advantage of vibrotactile over acoustic stimulation became particularly evident towards term, when the former elicited approximately twice as many foetal movements as the latter. One possible explanation is that, as pregnancy progress, the substantial gestational changes in the relative distribution of maternal tissue, amniotic fluid and foetal size and position may alter the transmission of mechanical vibrations to the foetus, potentially resulting in greater stimulation of his/her coetaneous mechanoreceptors (Lecanuet & Schaal, 1996) and, consequently, stronger somatosensory responses.

Importantly, modality-related differences were not only observed at the quantity level (i.e., responses frequency) but also at the quality level (i.e., responses directional orientation). Vibrotactile stimulation elicited more movements overall, with movement frequency increasing across gestational timepoints; however, these movements did not show directional accuracy towards the stimulated side. Acoustic stimulation elicited overall fewer movements, with a relatively stable response frequency across timepoints, but the eye movements were oriented toward the actual sound source more often than expected by chance (Figure 4). One reading is that the two modalities engage different components of the foetal motor response: a more generalised motor activation in response to vibrotactile stimulation, a more spatially oriented response to acoustic stimulation. This should be treated as a hypothesis. Apart from the findings by Reid et al., (2017), who reported foetal head turns directed towards or away from visual stimuli, evidence of directional orienting responses to external stimulation during prenatal development remains limited. Our findings, although requiring cautious interpretation, raise the possibility that eye movements may provide a sensitive behavioural marker of directional responses to lateralized acoustic stimuli. This finding is particularly interesting because it suggests that directional information may be reflected in foetal ocular behaviour even when the stimulation is not visual. The possibility that foetuses may exhibit some capacity to orient towards and localise sounds is also consistent with postnatal research suggesting that these mechanisms may become functional very early in development. For instance, newborn can orient towards and localise laterally presented auditory stimuli form the very first days of life (Muir and Field, 1979; Weiss et al., 1988; Muir et al., 1989; Morrongiello et al., 1994), even with ocular responses (Wertheimer, 1961).

Taken together, these findings suggest that acoustic and vibrotactile stimulation may offer complementary approaches to the investigation of foetal responsiveness. From a research perspective, acoustic stimulation may therefore represent a particularly interesting paradigm for investigating the emergence of attentional orienting responses before birth, as it allows directional behaviour to be examined in the absence of visual input. Conversely, the higher frequency of movements elicited by vibrotactile stimulation may make this modality particularly useful when the primary objective is to elicit and detect a behavioural response. This may be particularly relevant in clinical contexts, such as antepartum foetal surveillance, where the detection of foetal motor and/or cardiac responses is important to rapidly assess foetal wellbeing but may be challenging in the presence of confounding factors, such as foetal sleep states, which can temporarily reduce foetal movements and contribute to non-reactive cardiotocographic recordings (Tan et al., 2013) and thus misleading interpretations. In this respect, while acoustic stimulation may offer a more informative approach for investigating the spatial orientation of foetal responsiveness, vibrotactile stimulation may provide a more effective means of eliciting observable motor reactivity. These potential applications, however, remain to be explored.

To further complement the assessment of foetal responsiveness to acoustic and vibrotactile stimulation, our study also examined FHR by comparing changes in cardiac activity between experimental stimulations and control (sham) conditions. Our results showed that FHR was modulated by the external stimulations, with a significant pre-to-post increase (Figure 7). Importantly, such FHR pattern was not observed in the control (sham) condition, suggesting that the effects cannot be attributed to the ultrasound procedure itself (e.g., probe pressure). These findings suggest that experimental stimulation may also induce physiological changes, consistent with previous studies documenting FHR accelerations in response to sound and vibroacoustic stimuli during the same developmental period (Johansson et al., 1992; Hibiya et al., 2020). Notably, while behavioural responses showed modality-related specificity, with greater fetal movements during vibrotactile than acoustic stimulation, no comparable differences between sensory modalities or across gestational timepoints emerged in FHR. This suggests that motor and cardiac measures may capture distinct aspects of the fetal response, with motor activity potentially being more sensitive to modality-specific effects occurring during stimulation, whereas pre-to-post FHR changes may reflect a more general and sustained physiological arousal in response to sensory stimulation. Indeed, in our protocols, FHR was recorded immediately before and after the experimental tasks as a whole, precluding the assessment of short-term cardiac responses to individual stimulations. Despite this limitation, the observed pre-to-post modulation is suggestive of physiological effects that may extend beyond the immediate response to acoustic and vibrotactile stimulations. This interpretation is compatible with previous findings showing that stimulus-related changes in FHR can persist for up to 15 minutes following stimulation (Gagnon et al., 1986). Future studies recording also FHR immediately before and after individual acoustic and vibrotactile stimulations could help determine whether the dissociation between behavioural and physiological responses observed in the present study reflects differences in their sensitivity to stimulus modality and temporal dynamics.

Finally, the biometric and neuroanatomical measurements showed association with GA, consistent with previous reported patterns of foetal growth and brain development (Papageorghiou et al., 2014; Napolitano et al., 2020). While most measures increased with GA, the posterior ventricle diameter (PVD) and the anteroposterior insular length (API) showed negative associations, possibly reflecting the distinct developmental trajectories of these structures. Previous studies have reported that the size of the posteriori ventricular atrium does not necessarily increase with GA (Napolitano et al., 2020), while progressive opercularisation results in the increasing coverage of the insula during gestation (Chen et al., 2017).

Beyond allowing us to assess whether our sample was broadly consistent with established reference ranges, these measurements offer opportunities to further explore how foetal growth and the development of neural structures relate to stimulus-locked responsiveness. The integration of behavioural responses with biometric measurements and ultrasound-based assessments of neural structures may help identify associations between foetal development and sensory processing, contributing to the definition of typical developmental trajectories and, potentially, to their comparison with those observed in at-risk pregnancies.

## 6. Conclusions

Eye-lens and head movements can be tracked in the foetus in response to acoustic and vibrotactile stimulation, with accessible, non-invasive ultrasound methods. These responses were time-locked to stimulation, differed across sensory modalities and showed distinct developmental pattern across the third trimester: responsiveness to vibrotactile stimuli increase with gestational age, whereas responses to acoustic stimuli remained relatively stable and showed a more spatially oriented pattern. These differences suggest that responsiveness to external stimulation reflects the maturation of distinct sensory and motor systems, an interpretation that should be tested with larger samples and using matched stimulation intensities. Although both eye and head movements provided behavioural evidence of foetal responsiveness, eye movements were more frequent overall and, in the acoustic condition, were the only marker to show directional responses towards the stimulus source above chance level. This suggests that eye-lens movements may be particularly useful for investigating the directional component of foetal responses to external stimulation.

Overall, these findings highlight the potential of combining behavioural and physiological measures to investigate the development of foetal sensory responsiveness. The assessment of ocular movements in utero may also help establish continuity between prenatal and postnatal research, in which looking behaviour and orienting responses are widely used to investigate perceptual and cognitive abilities in newborns and infants.

Future research may build on this multi-measure approach to further investigate the developmental trajectories of foetal sensory responsiveness.

## ACKNOWLEDGMENTS

The authors are grateful to all the women who took part in the study for their cooperation.

## REFERENCE

1. Abrams, R. M., & Gerhardt, K. J. (2000). The acoustic environment and physiological responses of the fetus. Journal of perinatology: official journal of the California Perinatal Association, 20(8 Pt 2), S31–S36. 10.1038/sj.jp.7200445

2. Aslin R. N. (2007). What’s in a look?. Developmental science, 10(1), 48–53. 10.1111/j.1467-7687.2007.00563.x

3. Bieńkowska, M., & Mitas, A. W. (2018). Linear sound attenuation model for assessing external stimuli in prenatal period. Computers in biology and medicine, 100, 289–295. 10.1016/j.compbiomed.2017.10.013

4. Birnholz J. C. (1981). The development of human fetal eye movement patterns. Science (New York, N.Y.), 213(4508), 679–681. 10.1126/science.7256272

5. Birnholz, J. C., & Benacerraf, B. R. (1983). The development of human fetal hearing. Science (New York, N.Y.), 222(4623), 516–518. 10.1126/science.6623091

6. Borsani, E., Della Vedova, A. M., Rezzani, R., Rodella, L. F., & Cristini, C. (2019). Correlation between human nervous system development and acquisition of fetal skills: An overview. Brain & development, 41(3), 225–233. 10.1016/j.braindev.2018.10.009

7. Buss, C., Davis, E. P., Class, Q. A., Gierczak, M., Pattillo, C., Glynn, L. M., & Sandman, C. A. (2009). Maturation of the human fetal startle response: evidence for sex-specific maturation of the human fetus. Early human development, 85(10), 633–638. 10.1016/j.earlhumdev.2009.08.001

8. Chen, X., Li, S. L., Luo, G. Y., Norwitz, E. R., Ouyang, S. Y., Wen, H. X., Yuan, Y., Tian, X. X., & He, J. M. (2017). Ultrasonographic Characteristics of Cortical Sulcus Development in the Human Fetus between 18 and 41 Weeks of Gestation. Chinese medical journal, 130(8), 920– 928. 10.4103/0366-6999.204114

9. Craighero L. (2024). An embodied approach to fetal and newborn perceptual and sensorimotor development. Brain and cognition, 179, 106184. 10.1016/j.bandc.2024.106184

10. Craighero, L., Leo, I., Umiltà, C., & Simion, F. (2011). Newborns’ preference for goal-directed actions. Cognition, 120(1), 26–32. 10.1016/j.cognition.2011.02.011

11. Das, R., Jana, N., Arora, N., & Sengupta, S. (2020). Ultrasound assessment of fetal hearing response to vibroacoustic stimulation. The journal of maternal-fetal & neonatal medicine: the official journal of the European Association of Perinatal Medicine, the Federation of Asia and Oceania Perinatal Societies, the International Society of Perinatal Obstetricians, 33(14), 2326–2332. 10.1080/14767058.2018.1548600

12. Della Longa, L., Filippetti, M. L., Dragovic, D., & Farroni, T. (2020). Synchrony of Caresses: Does Affective Touch Help Infants to Detect Body-Related Visual-Tactile Synchrony?. Frontiers in psychology, 10, 2944. 10.3389/fpsyg.2019.02944

13. DiPietro, J. A., Kivlighan, K. T., Costigan, K. A., Rubin, S. E., Shiffler, D. E., Henderson, J. L., & Pillion, J. P. (2010). Prenatal antecedents of newborn neurological maturation. Child development, 81(1), 115–130. 10.1111/j.1467-8624.2009.01384.x

14. DiPietro, J. A., Costigan, K. A., & Voegtline, K. M. (2015). STUDIES IN FETAL BEHAVIOR: REVISITED, RENEWED, AND REIMAGINED. Monographs of the Society for Research in Child Development, 80(3), vii–94. 10.1111/mono.v80.3

15. Donovan, T., Dunn, K., Penman, A., Young, R. J., & Reid, V. M. (2020). Fetal eye movements in response to a visual stimulus. Brain and behavior, 10(8), e01676. 10.1002/brb3.1676

16. Draganova, R., Eswaran, H., Murphy, P., Huotilainen, M., Lowery, C., & Preissl, H. (2005). Sound frequency change detection in fetuses and newborns, a magnetoencephalographic study. NeuroImage, 28(2), 354–361. 10.1016/j.neuroimage.2005.06.011

17. Dunn, K., Reissland, N., & Reid, V. M. (2015). The functional foetal brain: A systematic preview of methodological factors in reporting foetal visual and auditory capacity. Developmental cognitive neuroscience, 13, 43–52. 10.1016/j.dcn.2015.04.002

18. Eswaran, H., Lowery, C. L., Wilson, J. D., Murphy, P., & Preissl, H. (2004). Functional development of the visual system in human fetus using magnetoencephalography. Experimental neurology, 190 Suppl 1, S52–S58. 10.1016/j.expneurol.2004.04.007

19. Eswaran, H., Lowery, C. L., Wilson, J. D., Murphy, P., & Preissl, H. (2005). Fetal magnetoencephalography--a multimodal approach. Brain research. Developmental brain research, 154(1), 57–62. 10.1016/j.devbrainres.2004.10.003

20. Fagard, J., Esseily, R., Jacquey, L., O’Regan, K., & Somogyi, E. (2018). Fetal Origin of Sensorimotor Behavior. Frontiers in neurorobotics, 12, 23. 10.3389/fnbot.2018.00023

21. Fantz R. L. (1963). Pattern Vision in Newborn Infants. Science (New York, N.Y.), 140(3564), 296–297. 10.1126/science.140.3564.296

22. Filippetti, M. L., Johnson, M. H., Lloyd-Fox, S., Dragovic, D., & Farroni, T. (2013). Body perception in newborns. Current biology: CB, 23(23), 2413–2416. 10.1016/j.cub.2013.10.017

23. Filippetti, M. L., Orioli, G., Johnson, M. H., & Farroni, T. (2015). Newborn Body Perception: Sensitivity to Spatial Congruency. Infancy: the official journal of the International Society on Infant Studies, 20(4), 455–465. 10.1111/infa.12083

24. Gagnon, R., Patrick, J., Foreman, J., & West, R. (1986). Stimulation of human fetuses with sound and vibration. American journal of obstetrics and gynecology, 155(4), 848–851. 10.1016/s0002-9378(86)80037-0

25. Gerhardt, K. J., & Abrams, R. M. (2000). Fetal exposures to sound and vibroacoustic stimulation. Journal of perinatology: official journal of the California Perinatal Association, 20(8 Pt 2), S21–S30. 10.1038/sj.jp.7200446

26. Grant-Beuttler, M., Glynn, L. M., Salisbury, A. L., Davis, E. P., Holliday, C., & Sandman, C. A. (2011). Development of Fetal Movement between 26 and 36-Weeks’ Gestation in Response to Vibro-Acoustic Stimulation. Frontiers in psychology, 2, 350. 10.3389/fpsyg.2011.00350

27. Hadders-Algra M. (2007). Putative neural substrate of normal and abnormal general movements. Neuroscience and biobehavioral reviews, 31(8), 1181–1190. 10.1016/j.neubiorev.2007.04.009

28. Hibiya-Motegi, R., Nakayama, M., Matsuoka, R., Takeda, J., Nojiri, S., Itakura, A., Koike, T., & Ikeda, K. (2020). Use of sound-elicited fetal heart rate accelerations to assess fetal hearing in the second and third trimester. International journal of pediatric otorhinolaryngology, 133, 110001. 10.1016/j.ijporl.2020.110001

29. Holst, M., Eswaran, H., Lowery, C., Murphy, P., Norton, J., & Preissl, H. (2005). Development of auditory evoked fields in human fetuses and newborns: a longitudinal MEG study. Clinical neurophysiology: official journal of the International Federation of Clinical Neurophysiology, 116(8), 1949–1955. 10.1016/j.clinph.2005.04.008

30. Hooker, D. (1952). The prenatal origin of behavior. 18th Porter Lecture Series. Lawrence, Kansas: University of Kansas Press.

31. Inácio, A. R., Nasretdinov, A., Lebedeva, J., & Khazipov, R. (2016). Sensory feedback synchronizes motor and sensory neuronal networks in the neonatal rat spinal cord. Nature communications, 7, 13060. 10.1038/ncomms13060

32. Johansson, B., Wedenberg, E., & Westin, B. (1992). Fetal heart rate response to acoustic stimulation in relation to fetal development and hearing impairment. Acta obstetricia et gynecologica Scandinavica, 71(8), 610–615. 10.3109/00016349209006229

33. Kanazawa, H., Yamada, Y., Tanaka, K., Kawai, M., Niwa, F., Iwanaga, K., & Kuniyoshi, Y. (2023). Open-ended movements structure sensorimotor information in early human development. Proceedings of the National Academy of Sciences of the United States of America, 120(1), e2209953120. 10.1073/pnas.2209953120

34. Kostović, I., & Jovanov-Milosević, N. (2006). The development of cerebral connections during the first 20-45 weeks’ gestation. Seminars in fetal & neonatal medicine, 11(6), 415–422. 10.1016/j.siny.2006.07.001

35. Kostović, I., & Judas, M. (2010). The development of the subplate and thalamocortical connections in the human foetal brain. Acta paediatrica (Oslo, Norway: 1992), 99(8), 1119–1127. 10.1111/j.1651-2227.2010.01811.x

36. Kurjak, A., Carrera, J., Medic, M., Azumendi, G., Andonotopo, W., & Stanojevic, M. (2005). The antenatal development of fetal behavioral patterns assessed by four-dimensional sonography. The journal of maternal-fetal & neonatal medicine: the official journal of the European Association of Perinatal Medicine, the Federation of Asia and Oceania Perinatal Societies, the International Society of Perinatal Obstetricians, 17(6), 401–416. 10.1080/14767050400029657

37. Lecanuet, J. P., & Schaal, B. (1996). Fetal sensory competencies. European journal of obstetrics, gynecology, and reproductive biology, 68(1-2), 1–23. 10.1016/0301-2115(96)02509-2

38. Lowery, C. L., Govindan, R. B., Preissl, H., Murphy, P., & Eswaran, H. (2009). Fetal neurological assessment using noninvasive magnetoencephalography. Clinics in perinatology, 36(3), 701– 709. 10.1016/j.clp.2009.07.003

39. Marx, V., & Nagy, E. (2015). Fetal Behavioural Responses to Maternal Voice and Touch. PloS one, 10(6), e0129118. 10.1371/journal.pone.0129118

40. Marx, V., & Nagy, E. (2017). Fetal behavioral responses to the touch of the mother’s abdomen: A Frame-by-frame analysis. Infant behavior & development, 47, 83–91. 10.1016/j.infbeh.2017.03.005

41. Matuz, T., Govindan, R. B., Preissl, H., Siegel, E. R., Muenssinger, J., Murphy, P., Ware, M., Lowery, C. L., & Eswaran, H. (2012). Habituation of visual evoked responses in neonates and fetuses: a MEG study. Developmental cognitive neuroscience, 2(3), 303–316. 10.1016/j.dcn.2012.03.001

42. Milh, M., Kaminska, A., Huon, C., Lapillonne, A., Ben-Ari, Y., & Khazipov, R. (2007). Rapid cortical oscillations and early motor activity in premature human neonate. Cerebral cortex (New York, N.Y.: 1991), 17(7), 1582–1594. 10.1093/cercor/bhl069

43. Morrongiello, B. A., Fenwick, K. D., Hillier, L., & Chance, G. (1994). Sound localization in newborn human infants. Developmental psychobiology, 27(8), 519–538. 10.1002/dev.420270805

44. Muir, D. W., Clifton, R. K., & Clarkson, M. G. (1989). The development of a human auditory localization response: a U-shaped function. Canadian journal of psychology, 43(2), 199–216. 10.1037/h0084220

45. Muir, D., & Field, J. (1979). Newborn infants orient to sounds. Child development, 50(2), 431–436.

46. Napolitano, R., Molloholli, M., Donadono, V., Ohuma, E. O., Wanyonyi, S. Z., Kemp, B., Yaqub, M. K., Ash, S., Barros, F. C., Carvalho, M., Jaffer, Y. A., Noble, J. A., Oberto, M., Purwar, M., Pang, R., Cheikh Ismail, L., Lambert, A., Gravett, M. G., Salomon, L. J., Bhutta, Z. A., … International Fetal and Newborn Growth Consortium for the 21st Century (INTERGROWTH-21st) (2020). International standards for fetal brain structures based on serial ultrasound measurements from Fetal Growth Longitudinal Study of INTERGROWTH-21st Project. Ultrasound in obstetrics & gynecology: the official journal of the International Society of Ultrasound in Obstetrics and Gynecology, 56(3), 359–370. 10.1002/uog.21990

47. Orioli, G., Filippetti, M. L., Gerbino, W., Dragovic, D., & Farroni, T. (2018). Trajectory Discrimination and Peripersonal Space Perception in Newborns. Infancy: the official journal of the International Society on Infant Studies, 23(2), 252–267. 10.1111/infa.12207

48. Papageorghiou, A. T., Ohuma, E. O., Altman, D. G., Todros, T., Cheikh Ismail, L., Lambert, A., Jaffer, Y. A., Bertino, E., Gravett, M. G., Purwar, M., Noble, J. A., Pang, R., Victora, C. G., Barros, F. C., Carvalho, M., Salomon, L. J., Bhutta, Z. A., Kennedy, S. H., Villar, J., & International Fetal and Newborn Growth Consortium for the 21st Century (INTERGROWTH-21st) (2014). International standards for fetal growth based on serial ultrasound measurements: the Fetal Growth Longitudinal Study of the INTERGROWTH-21st Project. Lancet (London, England), 384(9946), 869–879. 10.1016/S0140-6736(14)61490-2

49. Preissl, H., Lowery, C. L., & Eswaran, H. (2004). Fetal magnetoencephalography: current progress and trends. Experimental neurology, 190 Suppl 1, S28–S36. 10.1016/j.expneurol.2004.06.016

50. Reid, V. M., Dunn, K., Young, R. J., Amu, J., Donovan, T., & Reissland, N. (2017). The Human Fetus Preferentially Engages with Face-like Visual Stimuli. Current biology: CB, 27(12), 1825–1828.e3. 10.1016/j.cub.2017.05.044

51. Reissland, N., Francis, B., Aydin, E., Mason, J., & Schaal, B. (2014). The development of anticipation in the fetus: a longitudinal account of human fetal mouth movements in reaction to and anticipation of touch. Developmental psychobiology, 56(5), 955–963. 10.1002/dev.21172

52. Reissland, N., Wood, R., Einbeck, J., & Lane, A. (2020). Effects of maternal mental health on fetal visual preference for face-like compared to non-face like light stimulation. Early human development, 151, 105227. 10.1016/j.earlhumdev.2020.105227

53. Ronga, I., Poles, K., Pace, C., Fantoni, M., Luppino, J., Gaglioti, P., Todros, T., & Garbarini, F. (2025). At First Sight: Fetal Eye Movements Reveal a Preference for Face-Like Configurations From 26 Weeks of Gestation. Developmental science, 28(2), e13597. 10.1111/desc.13597

54. Ruben R. J. (1992). The ontogeny of human hearing. Acta oto-laryngologica, 112(2), 192–196. 10.1080/00016489.1992.11665402

55. Schleussner, E., Schneider, U., Kausch, S., Kähler, C., Haueisen, J., & Seewald, H. J. (2001). Fetal magnetoencephalography: a non-invasive method for the assessment of fetal neuronal maturation. BJOG: an international journal of obstetrics and gynaecology, 108(12), 1291– 1294. 10.1111/j.1471-0528.2001.00292.x

56. Shahidullah, S., & Hepper, P. G. (1994). Frequency discrimination by the fetus. Early human development, 36(1), 13–26. 10.1016/0378-3782(94)90029-9

57. Sohmer, H., Perez, R., Sichel, J. Y., Priner, R., & Freeman, S. (2001). The pathway enabling external sounds to reach and excite the fetal inner ear. Audiology & neuro-otology, 6(3), 109–116. 10.1159/000046817

58. Tan, K. H., Smyth, R. M., & Wei, X. (2013). Fetal vibroacoustic stimulation for facilitation of tests of fetal wellbeing. The Cochrane database of systematic reviews, 2013(12), CD002963. 10.1002/14651858.CD002963.pub2

59. Weiss, M. J., Zelazo, P. R., & Swain, I. U. (1988). Newborn response to auditory stimulus discrepancy. Child development, 59(6), 1530–1541.

60. Wertheimer M. (1961). Psychomotor coordination of auditory and visual space at birth. Science (New York, N.Y.), 134(3491), 1692. 10.1126/science.134.3491.1692

61. Zmyj, N., Jank, J., Schütz-Bosbach, S., & Daum, M. M. (2011). Detection of visual-tactile contingency in the first year after birth. Cognition, 120(1), 82–89. 10.1016/j.cognition.2011.03.001

62. Zoia, S., Blason, L., D’Ottavio, G., Bulgheroni, M., Pezzetta, E., Scabar, A., & Castiello, U. (2007). Evidence of early development of action planning in the human foetus: a kinematic study. Experimental brain research, 176(2), 217–226. 10.1007/s00221-006-0607-3

