## Supplementary Text for "Tracking stimulus-driven foetal responses across sensory modalities with 2D ultrasound: a longitudinal study along the third trimester"

These supplementary materials provide additional information on the study samples and their biometric characteristics, including neuroanatomical data acquired through 2D ultrasound. It also reports supplementary analyses of the inter-rater reliability of the offline coding and behavioural assessment. Finally, to support the findings reported in the main text, complementary analyses of the physiological (FHR) responses to stimulations in both longitudinal and full samples are presented.

#### 1. PARTICIPANTS

##### 1.1. Acoustic Experiment

The full sample for the AC task consisted of 36 pregnant women (mean age = 32.09 ± 0.42 years; mean BMI = 22.37 ± 0.33). A total of 82 ultrasound recording sessions were collected from these participants. Table below provides a detailed description of the full dataset across the different timepoint (Table 1S).

**Table 1S.** Gestational age (GA), foetal sex (M/F) and foetal position across timepoints in the Full sample of the acoustic task. Means GA are reported as mean days ± SEM and as weeks + days. Foetal presentation (cephalic vs breech) and counts of specific foetal head positions are reported for each timepoint.

| Timepoint | Foetal sex | range GA | mean GA | Foetal presentation | Foetal position |
| --- | --- | --- | --- | --- | --- |
| **Tp1 (31)** | 14 M<br>17 F | 176-201 (d) | 187.94 ± 1.20 (d)<br>**≈ 27+1 (w+d)** | Cephalic (23)<br>Breech (8) | OA (1); OP (1); LOA (5); ROP (3); LOP (5); LOT (6); ROT (2)<br>RSA (1); LSA (1); LSP (1); RST (3); LST (2); |
| **Tp2 (28)** | 13 M<br>15 F | 217-242 (d) | 228.75 ± 1.52 (d)<br>**≈ 32+6 (w+d)** | Cephalic (25)<br>Breech (3) | OA (2); OP (2); LOA (5); ROP (4); LOP (3); ROT (3); LOT (6);<br>RSP(2); LSP(1); |
| **Tp3 (23)** | 11 M<br>12 F | 246-273 (d) | 257 ± 1.34 (d)<br>**≈ 37+0 (w+d)** | Cephalic (21)<br>Breech (2) | OP (2); OA (2); ROA (2); LOA (3); ROP (1); LOP (4); ROT (2); LOT (5);<br>LSA (1); LSP (1); |

Foetal position: OA = Occiput Anterior; OP = Occiput Posterior; ROA = Right Occiput Anterior; LOA = Left Occiput Anterior; ROP = Right Occiput Posterior; LOP = Left Occiput Posterior; ROT = Right Occiput Transeverse; LOT = Left Occiput Transverse (cephalic positions); RSA = Right Sacrum Anterior; LSA = Left Sacrum Anterior; RSP = Right Sacrum Posterior; LSP = Left Sacrum Posterior; RST = Right Sacrum Transeverse; LST = Left Sacrum Transverse (breech positions).

##### 1.2. Vibrotactile Experiment

The full sample for the VT task consisted of 32 pregnant women (mean age = 32.17 ± 0.45 years; mean BMI = 22.17 ± 0.36). A total of 74 ultrasound recording sessions were collected from these participants. Table below provides a detailed description of the full dataset across the different timepoint (Table 2S).

**Table 2S**. Gestational age (GA), foetal sex (M/F) and foetal position across timepoints in the Full sample of the vibrotactile task. Means GA are reported as mean days ± SEM and as weeks + days. Foetal presentation (cephalic vs breech) and counts of specific foetal head positions are reported for each timepoint.

| Timepoint | Foetal sex | range GA | mean GA | Foetal presentation | Foetal position |
|---|---|---|---|---|---|
| **Tp1 (28)** | 11 M<br>17 F | 176-201 (d) | 188,11 ± 1.20 (d)<br>**≈ 27+0 (w+d)** | Cephalic (20)<br>Breech (8) | OA (2); OP (2); LOA (4); ROA(2); LOP (3); ROP(2); LOT (5);<br>LSA (1); RST (3); LST (4); |
| **Tp2 (24)** | 12 M<br>12 F | 215-242 (d) | 228.88 ± 1.66 (d)<br>**≈ 33+0 (w+d)** | Cephalic (24)<br>Breech (0) | OA (2); OP (2); LOA (8); ROP (3); LOP (4); ROT (2); LOT (3); |
| **Tp3 (22)** | 11 M<br>11 F | 246-273 (d) | 256,82 ± 1.34 (d)<br>**≈ 37+0 (w+d)** | Cephalic (22)<br>Breech (0) | ROA (3); LOA (4); ROP (3); LOP (3); ROT (5); LOT (4); |

Foetal position: OA = Occiput Anterior; OP = Occiput Posterior; ROA = Right Occiput Anterior; LOA = Left Occiput Anterior; ROP = Right Occiput Posterior; LOP = Left Occiput Posterior; ROT = Right Occiput Transeverse; LOT = Left Occiput Transverse (cephalic positions); RSA = Right Sacrum Anterior; LSA = Left Sacrum Anterior; RSP = Right Sacrum Posterior; LSP = Left Sacrum Posterior; RST = Right Sacrum Transeverse; LST = Left Sacrum Transverse (breech positions).

### 2. BIOMETRICS AND NEUROANATOMICAL MEASURES

Standard biometry parameters and more specific neurodevelopmental measures were collected at each timepoint. Specifically, we measured: the head circumference (HC), the abdominal circumference (AC), the femur diaphysis length (FL), the posterior ventricular diameter (PVD), the transverse cerebellar diameter (TCD), the thalamic nuclei dimension (ThN), the width of the cortical layers (CW), the antero-posterior dimension of the insula (AP insula) and its depth, as well as the maternal tissue thickness. All the measurements were performed on frozen images with an outer-to-outer placement of callipers and are reported here in millimetres, except for the maternal tissue thickness, which is reported in centimetres. The anatomical brain regions classification has been performed based on the national SIEOG (Società Italiana di Ecografia Ostetrica e Ginecologica e Metodologie Biofisiche) standards[1,2] and in line with the international ISUOG (International Society of Ultrasound in Obstetrics and Gynecology) guidelines for the acquisition of foetal biometrics with Ultrasound[3]. For the details of the imaging plans obtained for each measurement see the previous work by Ronga et al., 2025[4].

#### 2.1. Acoustic sample biometrics

**Table 3S**. Biometric measurements obtained from the Longitudinal Acoustic Sample across the three timepoints. G.A = gestational age (days); HC = Head Circumference; AC = Abdominal Circumference; FL = Femoral Length; PVD = posterior ventricular diameter; TCD = transverse cerebellar diameter; ThN = thalamic nuclei dimension; CW = Cortical thickness; AP INSULA = anteroposterior insular dimension; Depth insula = insular depth; Maternal tissue thickness (cm). Empty cells indicate missing data. The mean of each column is reported in the final row.

| TIMEPOINT 1 (~27 Wks G.A) | | | | | | | | | | | |
|---|---|---|---|---|---|---|---|---|---|---|---|
| **Subj ID** | **G.A. (days)** | **HC** | **AC** | **FL** | **PVD** | **TCD** | **ThN** | **CW** | **AP INSULA** | **DEPTH INSULA** | **Maternal tissue thickness (cm)** |
| 1 | 178 | 248,37 | 226,55 | 45,7 | 5,3 | 28,6 | 15,3 | 9,5 | 11,1 | 11,4 | 0,74 |
| 2 | 194 | 254,75 | 236,91 | 53,6 | 6,1 | 33,2 | 18,4 | 11,1 | 9,3 | 12,8 | 1,53 |
| 3 | 195 | 270,51 | 237,70 | 53,7 | 6,8 | 33,8 | 18,3 | 11,1 | 12,9 | 17 | 3,19 |
| 4 | 199 | 255,60 | 232,36 | 52,40 | 6,70 | 32,70 | 14,50 | 10,60 | 5,80 | 8,70 | 2,08 |
| 5 | 192 | 262,98 | 219,64 | 52,8 | 6,4 | 33,5 | 15,7 | 10,7 | 10,6 | 12,6 | 0,42 |
| 6 | 179 | 242,41 | 220,11 | 46,8 | 6 | 30,2 | 13,3 | 8,7 | 9,1 | 13,8 | 1,4 |
| 7 | 187 | 241,00 | 214,62 | 47,3 | 7,9 | 31,6 | 17,3 | 6,5 | 8,4 | 12,6 | 1,26 |
| 8 | 190 | 259,84 | 227,81 | 54,8 | 6,6 | 34,2 | 17,8 | 10,9 | 11,4 | 7,4 | 0,87 |
| 9 | 186 | 241,31 | 208,50 | 45,9 | 6,8 | 27,8 | 14,1 | 10,6 | 14,6 | 8,1 | 1,17 |
| 10 | 176 | 235,66 | 215,56 | 42,4 | 5,7 | 30,9 | 16 | 10,7 | 13,5 | 9,1 | 1,05 |
| 11 | 182 | 230,79 | 230,63 | 48,6 | 7,5 | 28,5 | 14,2 | 11,1 | 12,4 | 7 | 1,66 |
| 12 | 182 | 228,28 | 207,24 | 44,6 | 5,6 | 28,7 | 14,5 | 11 | 13,9 | 8,5 | 0,75 |
| 13 | 189 | 242,41 | 211,17 | 49,1 | 8,5 | 28 | 15,3 | 11,5 | 14,8 | 8,8 | 1,06 |
| 14 | 182 | 227,65 | 189,50 | 42,4 | 6,9 | 28,6 | 14,4 | 9,9 | 13 | 8,1 | 0,78 |
| 15 | 186 | 235,66 | 194,68 | 47,7 | 6 | 31 | 15 | 11,6 | 5 | 10,7 | 1,7 |
| 16 | 191 | 241,31 | 217,13 | 47,9 | 4,8 | 30,8 | 15,4 | 10,4 | 7,4 | 11,7 | 1,13 |
| 17 | 183 | 234,40 | 209,60 | 47,8 | 6 | 31,2 | 15,4 | 10,3 | 7,3 | 9,9 | 0,7 |
| 18 | 193 | 255,60 | 221,06 | 50 | 3,1 | 31,9 | 15,5 | 11,1 | 6 | 10,1 | 0,87 |
| **Mean** | **187** | **244,92** | **217,82** | **48,53** | **6,26** | **30,84** | **15,58** | **10,41** | **10,36** | **10,46** | **1,24** |
| **TIMEPOINT 2 (~32 Wks G.A)** | | | | | | | | | | | |
| **Subj ID** | **G.A. (days)** | **HC** | **AC** | **FL** | **PVD** | **TCD** | **ThN** | **CW** | **AP INSULA** | **DEPTH INSULA** | **Maternal tissue thickness (cm)** |
| 1 | 227 | 312,59 | 294,38 | 63,8 | 6,7 | 41,3 | 16 | 11,9 | 8,5 | 9,1 | 0,59 |
| 2 | 222 | 298,14 | 270,98 | 62,3 | 4,6 | 40 | 18,7 | 10,4 | 9 | 10,3 | 1,28 |
| 3 | 223 | 295,32 | 270,51 | 63,8 | 6 | 42,7 | 23,7 | 14 | 8,5 | 12,3 | 1,95 |
| 4 | 234 | 305,68 | 274,28 | 64,3 | 6,1 | 42 | 17,1 | 12,8 | 8,4 | 8,6 | 0,89 |
| 5 | 220 | 294,85 | 284,48 | 59,1 | 6 | 43,6 | 16,8 | 15 | 12,8 | 8,2 | 0,49 |
| 6 | 220 | 308,19 | 275,69 | 58,2 | 4,8 | 41,2 | 14 | 11,3 | 11,8 | 13,6 | 1,47 |
| 7 | 236 | 299,56 | 291,55 | 60,8 | 5,8 | 44,4 | 16,8 | 19,6 | 10,4 | 7,3 | 1,13 |
| 8 | 234 | 313,22 | 290,92 | 58,8 | 5,3 | 45,3 | 19,8 | 16,4 | 10,4 | 13 | 0,8 |
| 9 | 237 | 290,45 | 280,25 | 63,3 | 8,5 | 40,5 | 18,5 | 14,5 | 6,4 | 11,4 | 0,76 |
| 10 | 227 | 301,13 | 300,18 | 60,1 | 5,2 | 41,1 | 23,7 | 15,5 | 9,1 | 12,5 | 0,91 |
| 11 | 217 | 284,80 | 269,73 | 62 | 5,9 | 38,5 | 17,5 | 15,6 | 6,5 | 9,5 | 1,33 |
| 12 | 217 | 275,22 | 270,04 | 57,6 | 4,6 | 36,3 | 12,3 | 12,5 | 11,1 | 7,5 | 0,63 |
| 13 | 226 | 294,59 | 273,32 | 62,3 | 2,85 | 41,58 | 14,8 | 14,6 | 9,4 | 11,8 | 0,68 |
| 14 | 236 | 295,00 | 316,20 | 64,8 | 6,6 | 43 | 16,8 | 16,2 | 9,2 | 15 | 0,88 |
| 15 | 242 | 284,80 | 285,74 | 62 | 4 | 42 | 15,4 | 16 | 8,2 | 9,2 | 1,15 |
| 16 | 220 | 290,92 | 274,75 | 57,4 | 4,6 | 38 | 18,3 | 13,2 | 9,8 | 8,8 | 1,6 |
| 17 | 218 | 286,84 | 281,34 | 57 | 5,8 | 38 | 18,7 | 12,6 | 7,2 | 9,5 | 0,79 |
| 18 | 242 | 312,12 | 303,01 | 63,3 | 2,7 | 42 | 18,6 | 15 | 4,6 | 11,6 | 0,63 |
| **Mean** | **228** | **296,86** | **283,74** | **61,16** | **5,34** | **41,19** | **17,64** | **14,28** | **8,96** | **10,51** | **1,00** |
| **TIMEPOINT 3 (~37 Wks G.A)** | | | | | | | | | | | |
| **Subj ID** | **G.A. (days)** | **HC** | **AC** | **FL** | **PVD** | **TCD** | **ThN** | **CW** | **AP INSULA** | **DEPTH INSULA** | **Maternal tissue thickness (cm)** |
| 1 | 262 | 337,55 | 326,87 | 68 | 6,2 | 56 | 18,2 | 16,3 | 8,4 | 16 | 0,76 |
| 2 | 258 | 321,90 | 318,43 | 69,7 | 4,9 | 52,3 | 18,2 | 12,3 | 6,3 | | 0,9 |
| 3 | 259 | 328,92 | 314,00 | 69,2 | 5,4 | 52.8* | 20,2 | 15,5 | 9,5 | 13,6 | 1,27 |
| 4 | 255 | 333,94 | 306,78 | 74,4 | 5,1 | 48,7 | 20,2 | 13,1 | 7,9 | 10,9 | 0,98 |
| 5 | 262 | 326,25 | 349,95 | 70,3 | 3,2 | 53,5 | 22 | 16,8 | 7,3 | 15,1 | 0,8 |
| 6 | 255 | 335,98 | 336,45 | 70 | 5,8 | 50,7 | 20 | 17,3 | 7,4 | 14,2 | 1,05 |
| 7 | 250 | 307,09 | 296,73 | 69 | 8,6 | 42,5 | 20,4 | 15,8 | 6 | 6,7 | 0,7 |
| 8 | 255 | 328,29 | 308,82 | 63,2 | 3,2 | 53,9 | 21,7 | 15,5 | 7,6 | 13,8 | 0,5 |
| 9 | 263 | 333,78 | 334,72 | 71,5 | 6,5 | 49,7 | 21,5 | 16,6 | 6,9 | 13,2 | 1,44 |
| 10 | 253 | 327,19 | 340,69 | 66,7 | 5,3 | 42,4 | 19,5 | 16,4 | 11,4 | 11,1 | 1,23 |
| 11 | 246 | 327,03 | 311,17 | 70,7 | 6,8 | 47,3 | 20,8 | 17 | 5,2 | 13,3 | 1,5 |
| 12 | 246 | 297,83 | 300,81 | 65,2 | 5,5 | 47,5 | 20,5 | 16,8 | 10,5 | 13,2 | 1,06 |
| 13 | 250 | 299,71 | 288,72 | 67,2 | 4,3 | 43,7 | 17,2 | 18 | 11,2 | 9 | 0,71 |
| 14 | 273 | 309,45 | 335,04 | 69 | 5,3 | 52,9 | 17,3 | 17,1 | 6,4 | 9,2 | 0,82 |
| 15 | 263 | 303,17 | 318,55 | 69,4 | 3,1 | 53,6 | 16,6 | 16 | 7,3 | 9,2 | 1,54 |
| 16 | 256 | 316,98 | 310,55 | 66,3 | 2,8 | 52 | 18,2 | 17 | 7,6 | 10,2 | 0,84 |
| 17 | 260 | 309,45 | 321,07 | 75 | 5 | 51,6 | 18,6 | 17 | | | 0,57 |
| 18 | 256 | 312,90 | 299,87 | 68,1 | 2,9 | 44,2 | 15,2 | 15,2 | 12,5 | 6,3 | 0,46 |
| **Mean** | **257** | **319,86** | **317,74** | **69,05** | **4,99** | **49,56** | **19,24** | **16,09** | **8,20** | **11,56** | **0,95** |

#### 2.2. Vibrotactile sample biometrics

**Table 4S**. Biometric measurements obtained from the Longitudinal Vibrotactile Sample across the three timepoints. G.A = gestational age (days); HC = Head Circumference; AC = Abdominal Circumference; FL = Femoral Length; PVD = posterior ventricular diameter; TCD = transverse cerebellar diameter; ThN = thalamic nuclei dimension; CW = Cortical thickness; AP INSULA = anteroposterior insular dimension; Depth insula = insular depth; Maternal tissue thickness (cm). Empty cells indicate missing data. The mean of each column is reported in the final row.

| TIMEPOINT 1 (~27 Wks G.A.) | | | | | | | | | | | |
|---|---|---|---|---|---|---|---|---|---|---|---|
| **Subj ID** | **G.A. (days)** | **HC** | **AC** | **FL** | **PVD** | **TCD** | **ThN** | **CW** | **AP INSULA** | **DEPTH INSULA** | **Maternal tissue thickness (cm)** |
| 1 | 190 | 259,84 | 227,18 | 54,0 | 6,6 | 34,2 | 17,8 | 10,9 | 11,4 | 7,4 | 0,87 |
| 2 | 194 | 279,46 | 245,55 | 49,6 | 5,3 | 37,0 | 15,5 | 10,1 | 11,7 | 11,5 | 1,03 |
| 3 | 186 | 241,31 | 208,50 | 45,9 | 6,8 | 27,8 | 14,1 | 10,6 | 14,6 | 8,1 | 1,17 |
| 4 | 176 | 235,66 | 215,56 | 42,4 | 5,7 | 30,9 | 16,0 | 10,7 | 13,5 | 9,1 | 1,05 |
| 5 | 182 | 230,79 | 230,63 | 48,6 | 7,5 | 28,5 | 14,2 | 11,1 | 12,4 | 7,0 | 1,66 |
| 6 | 182 | 228,28 | 207,24 | 44,6 | 5,6 | 28,7 | 14,5 | 11,0 | 13,9 | 8,5 | 0,75 |
| 7 | 189 | 242,41 | 211,17 | 49,1 | 8,5 | 28,0 | 15,3 | 11,5 | 14,8 | 8,8 | 1,06 |
| 8 | 182 | 227,65 | 189,50 | 42,4 | 6,9 | 28,6 | 14,4 | 9,9 | 13,0 | 8,1 | 0,78 |
| 9 | 194 | 257,01 | 239,74 | 53,5 | 4,9 | 33,1 | 14,1 | 13,2 | 9,6 | 9,5 | 1,02 |
| 10 | 186 | 235,66 | 194,68 | 47,7 | 6,0 | 31,0 | 15,0 | 11,6 | 5,0 | 10,7 | 1,70 |
| 11 | 191 | 241,31 | 217,13 | 47,9 | 4,8 | 30,8 | 15,4 | 10,4 | 7,4 | 11,7 | 1,13 |
| 12 | 186 | 252,14 | 230,32 | 46,7 | 5,3 | 42,0 | 15,6 | 12,0 | 9,3 | 10,6 | 2,00 |
| 13 | 193 | 255,60 | 221,06 | 50,0 | 3,1 | 31,9 | 15,5 | 11,1 | 6,0 | 10,1 | 0,87 |
| 14 | 185 | 244,14 | 229,53 | 48,5 | 5,2 | 28,4 | 17,7 | 10,4 | 9,4 | 8,7 | 1,66 |
| 15 | 185 | 240,84 | 220,74 | 51,2 | 4,2 | 31,9 | 13,3 | 12,2 | 9,1 | 8,5 | 0,93 |
| 16 | 183 | 234,72 | 217,29 | 48,0 | 2,9 | 29,0 | 16,1 | 9,8 | 9,1 | 7,0 | 1,70 |
| 17 | 193 | 265,33 | 224,35 | 50,3 | 4,6 | 32,8 | 12,5 | 12,6 | 10,0 | 11,9 | 0,84 |
| 18 | 184 | 229,69 | 217,45 | 44,4 | 2,7 | 29,2 | 12,8 | 9,8 | 10,6 | 8,6 | 1,10 |
| **Mean** | **187** | **244,54** | **219,31** | **48,04** | **5,37** | **31,32** | **14,99** | **11,05** | **10,60** | **9,21** | **1,18** |
| **TIMEPOINT 2 (~32 Wks G.A.)** | | | | | | | | | | | |
| **Subj ID** | **G.A. (days)** | **HC** | **AC** | **FL** | **PVD** | **TCD** | **ThN** | **CW** | **AP INSULA** | **DEPTH INSULA** | **Maternal tissue thickness (cm)** |
| 1 | 234 | 313,22 | 290,92 | 58,8 | 6,7 | 45,3 | 19,8 | 16,4 | 10,4 | 13,0 | 0,80 |
| 2 | 229 | 317,45 | 300,18 | 56,3 | 6,2 | 46,5 | 17,7 | 18,7 | 12,0 | 12,0 | 0,76 |
| 3 | 237 | 290,45 | 280,25 | 63,3 | 8,5 | 40,5 | 18,5 | 14,5 | 6,4 | 11,4 | 0,76 |
| 4 | 227 | 301,13 | 300,18 | 60,1 | 5,2 | 41,1 | 23,7 | 15,5 | 9,1 | 12,5 | 0,91 |
| 5 | 217 | 284,80 | 269,73 | 62,0 | 5,9 | 38,5 | 17,5 | 15,6 | 6,5 | 9,5 | 1,33 |
| 6 | 217 | 275,22 | 270,04 | 57,6 | 4,6 | 36,3 | 12,3 | 12,5 | 11,1 | 7,5 | 0,63 |
| 7 | 226 | 294,59 | 273,32 | 62,3 | 2,9 | 41,6 | 14,8 | 14,6 | 9,4 | 11,8 | 0,68 |
| 8 | 236 | 295,00 | 316,20 | 64,8 | 6,6 | 43,0 | 16,8 | 16,2 | 9,2 | 15,0 | 0,88 |
| 9 | 215 | 284,80 | 284,01 | 61,5 | 5,1 | 42,9 | 21,4 | 15,3 | 14,7 | 10,5 | 0,64 |
| 10 | 242 | 284,80 | 285,74 | 62,0 | 4,0 | 42,0 | 15,4 | 16,0 | 8,2 | 9,2 | 1,15 |
| 11 | 222 | 290,92 | 274,75 | 57,4 | 4,6 | 38,0 | 18,3 | 13,2 | 9,8 | 8,8 | 1,60 |
| 12 | 223 | 297,20 | 290,61 | 58,2 | 4,4 | 41,7 | 17,9 | 14,7 | 9,0 | 8,6 | 1,32 |
| 13 | 242 | 312,12 | 303,01 | 63,3 | 2,7 | 42,0 | 18,6 | 15,0 | 4,6 | 11,6 | 0,63 |
| 14 | 227 | 308,51 | 278,99 | 65,2 | 3,3 | 39,0 | 18,8 | 14,6 | 10,2 | 9,3 | 0,62 |
| 15 | 227 | 292,33 | 301,60 | 57,2 | 4,0 | 40,6 | 20,6 | 15,2 | 5,9 | 12,6 | 0,98 |
| 16 | 229 | 283,54 | 272,08 | 58,7 | 2,3 | 40,4 | 16,1 | 15,3 | 5,6 | 8,9 | |
| 17 | 228 | 314,31 | 296,73 | 62.3 | 4,3 | 41,1 | 20,0 | 17,0 | 7,2 | 14,9 | 1,50 |
| 18 | 228 | 294,06 | 295,47 | 67,5 | 3,9 | 41,1 | 16,5 | 14,5 | 7,8 | 11,1 | 0,83 |
| **Mean** | **228** | **296,36** | **287,99** | **60,95** | **4,73** | **41,20** | **18,04** | **15,27** | **8,73** | **11,01** | **0,94** |
| **TIMEPOINT 3 (~37 Wks G.A.)** | | | | | | | | | | | |
| **Subj ID** | **G.A. (days)** | **HC** | **AC** | **FL** | **PVD** | **TCD** | **ThN** | **CW** | **AP INSULA** | **DEPTH INSULA** | **Maternal tissue thickness (cm)** |
| 1 | 255 | 328,29 | 308,82 | 63,2 | 3,2 | 53,9 | 21,7 | 15,5 | 13,8 | 7,6 | 0,50 |
| 2 | 262 | 332,53 | 342,26 | 68,0 | 6,7 | 54,2 | 26,0 | 17,6 | | | 2,00 |
| 3 | 263 | 333,78 | 334,72 | 71,5 | 6,5 | 49,7 | 21,5 | 16,6 | 6,9 | 13,2 | 1,44 |
| 4 | 253 | 327,19 | 340,69 | 66,7 | 5,3 | 42,4 | 19,5 | 16,4 | 11,4 | 11,1 | 1,23 |
| 5 | 246 | 327,03 | 311,17 | 70,7 | 6,8 | 47,3 | 20,8 | 17,0 | 5,2 | 13,3 | 1,50 |
| 6 | 246 | 297,83 | 300,81 | 65,2 | 5,5 | 47,5 | 20,5 | 16,8 | 10,5 | 13,2 | 1,06 |
| 7 | 250 | 299,71 | 288,72 | 67,2 | 4,3 | 43,7 | 17,2 | 18,0 | 11,2 | 9,0 | 0,71 |
| 8 | 273 | 309,45 | 335,04 | 69,0 | 5,3 | 52,9 | 17,3 | 17,1 | 6,4 | 9,2 | 0,82 |
| 9 | 264 | 322,64 | 320,28 | 72,8 | 4,4 | 45,6 | 22,7 | 17,2 | 5,5 | 12,3 | 0,72 |
| 10 | 263 | 303,17 | 318,55 | 69,4 | 3,1 | 53,6 | 16,6 | 16,0 | 7,3 | 9,2 | 1,54 |
| 11 | 256 | 316,98 | 310,55 | 66,3 | 2,8 | 52,0 | 18,2 | 17,0 | 7,6 | 10,2 | 0,84 |
| 12 | 251 | 334,57 | 329,39 | 58,7 | 2,6 | 49,7 | 19,4 | 17,1 | 9,7 | 11,0 | 1,01 |
| 13 | 256 | 312,90 | 298,30 | 68,0 | 2,9 | 44,0 | 15,2 | 15,2 | 6,3 | 12,5 | 0,47 |
| 14 | 254 | 339,12 | 326,56 | 68,0 | 35,0 | 52,7 | 17,5 | 17,9 | 5,3 | 14,0 | 0,70 |
| 15 | 255 | 326,72 | 332,21 | 65,6 | 5,4 | 50,0 | 21,4 | 17,7 | 7,0 | 10,7 | 0,74 |
| 16 | 258 | 298,46 | 323,89 | 69,2 | 1,5 | 42,3 | 20,2 | 16,6 | 4,3 | 9,0 | 1,25 |
| 17 | 256 | 317,30 | 337,08 | 72,5 | 4,6 | 42,0 | 15,8 | 19,6 | 5,0 | 14,7 | 0,88 |
| 18 | 256 | 309,76 | 311,33 | 66,0 | 4,6 | 50,6 | 18,3 | 16,9 | 9,7 | 11,0 | 0,72 |
| **Mean** | **257** | **318,74** | **320,58** | **67,67** | **6,14** | **48,56** | **19,43** | **17,01** | **7,83** | **11,25** | **1,01** |

### 3. SUPPLEMENTARY ANALYSES

#### 3.1. Inter-rater agreement

Inter-rater agreement was assessed trial-by-trial on all the longitudinal dataset, by calculating the percentage of *during*-segments in which the two independent raters agreed on the presence or absence of foetal movements. Trials classified as non-codable (NC) by either rater were excluded from the calculation. Cohen's kappa was additionally calculated to account for agreement expected by chance.

Results showed that the inter-rater agreement between the two independent raters was 83% for the eyes and 90% for the head movements across codable trials, with Cohen's Kappas of 0.68 and 0.72 respectively, indicating substantial agreement between the two independent raters.

Consistent with the influence of foetal position and movements on eye-lens visualization during ultrasound acquisition, a higher proportion of trials was codable for the gross movements of the head (98% acoustic experiment; 99% trials vibrotactile experiment) than for the finer eye movements (88% acoustic experiment; 90% trials vibrotactile experiment).

#### 3.2. Foetal Heart Rate (FHR)

The main text reported analyses comparing pre-to-post changes in FHR between the experimental condition (i.e., acoustic and vibrotactile stimulation) and a control condition (i.e., measurements obtained before and after the ultrasound examination for biometric assessment, without experimental stimulation). These analyses were conducted on a subsample of eight participants per experiment (24 sessions each), for whom complete pre- and post-measurements were available in both conditions across all timepoint, as control measurements were introduced at a later stage of the study.

The analyses presented here extend the investigation of FHR changes within the experimental condition alone to the larger samples available for both tasks, including the full samples and the longitudinal subsamples.

Due to missing data resulting from incomplete recordings at one of the three sessions, the full samples comprised 80 observations for the acoustic experiment (30 participants tested at Tp1, 28 at Tp2, and 22 at Tp3) and 68 observations for the vibrotactile experiment (25 participants tested at Tp1, 21 at Tp2, and 22 at Tp3). The longitudinal samples included 16 participants per experiment, each assessed at all three timepoints (N=48 observations per experiment).

Analyses were conducted separately, for each experiment and sample. LMMs were fitted, including Time Window (pre- vs. post-stimulation) and Timepoint (Tp1, Tp2, and Tp3) as fixed effects, and Participants as a random intercept to account for repeated measurements. Main effects and interactions were examined in each model.

Across both experiments and sample type, the analyses consistently revealed a significant main effect of Time Window, indicating higher FHR following stimulation compared with pre-stimulation measurements ($p \leq 0.001$; Figure 1S). No additional significant main effects of interactions were observed.

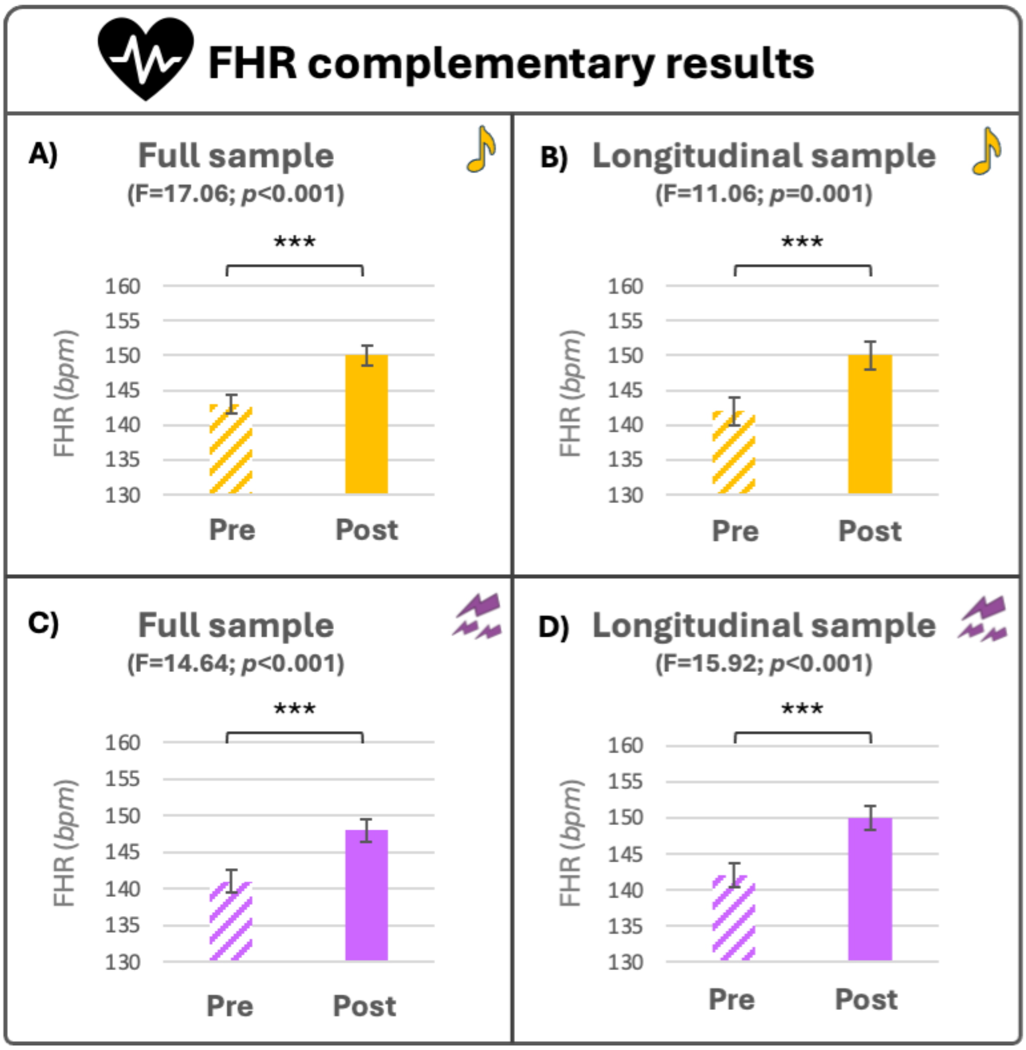



**Figure 1S.** Supplementary analyses of FHR modulation following acoustic and vibrotactile stimulation. **A-B.** Estimated marginal means (EMMs ± SEM) of FHR before stimulation (Pre, *stripped yellow*) and after stimulation (Post, *solid yellow*) in the acoustic experiment, for the full sample (**A**, N=80 total observations) and longitudinal subsample (**B**, N=48 total observations). **C-D.** Corresponding EMMs for vibrotactile stimulation (Pre, *stripped purple;* Post, *solid purple*) in the full sample (**C**, N=68 total observations) and longitudinal subsample (**D**, N=48 total observations). FHR is expressed in beats per minute (bpm). *** $p \leq 0.001$.

These findings complement and further support the results reported in the main text, where the model also included the control condition.

#### References:

The Italian Society For Ultrasound In Obstetrics And Gynecology Sieog (2022). The Italian guidelines on ultrasound in obstetrics and gynecology: Executive summary of recommendations for practice. European journal of obstetrics, gynecology, and reproductive biology, 279, 176–182. https://doi.org/10.1016/j.ejogrb.2022.10.016

Papageorghiou, A. T., Ohuma, E. O., Altman, D. G., Todros, T., Cheikh Ismail, L., Lambert, A., Jaffer, Y. A., Bertino, E., Gravett, M. G., Purwar, M., Noble, J. A., Pang, R., Victora, C. G., Barros, F. C., Carvalho, M., Salomon, L. J., Bhutta, Z. A., Kennedy, S. H., Villar, J., & International Fetal and Newborn Growth Consortium for the 21st Century (INTERGROWTH-21st) (2014). International standards for fetal growth based on serial ultrasound measurements: the Fetal Growth Longitudinal Study of the INTERGROWTH-21st Project. Lancet (London, England), 384(9946), 869–879. https://doi.org/10.1016/S0140-6736(14)61490-2

Khalil, A., Sotiriadis, A., D'Antonio, F., Da Silva Costa, F., Odibo, A., Prefumo, F., Papageorghiou, A. T., & Salomon, L. J. (2024). ISUOG Practice Guidelines: performance of third-trimester obstetric ultrasound scan. Ultrasound in obstetrics & gynecology: the official journal of the International Society of Ultrasound in Obstetrics and Gynecology, 63(1), 131–147. https://doi.org/10.1002/uog.27538

Ronga, I., Poles, K., Pace, C., Fantoni, M., Luppino, J., Gaglioti, P., Todros, T., & Garbarini, F. (2025). At First Sight: Fetal Eye Movements Reveal a Preference for Face-Like Configurations From 26 Weeks of Gestation. Developmental science, 28(2), e13597. https://doi.org/10.1111/desc.13597
